# CRBN MD Database: A Standardized Atlas of Receptor–Neosurface Organization in Molecular-Glue Ternary Complexes

**DOI:** 10.64898/2026.12.14.774073

**Authors:** Xiyuan Mao, Zhaoqi Shi, Mingyu Xu, Zaixing Yang

**Affiliations:** Institute of Quantitative Biology, College of Life Sciences, Zhejiang University, Hangzhou 310058, China; Future Learning Center, Zhejiang University, Hangzhou 310058, China; School of Robotics, Chengdu Technological University, Chengdu 611730, China

**Keywords:** cereblon, ternary-complex dynamics, molecular dynamics atlas, MaSIF neosurface, unsupervised classification, ensemble-based analog screening

## Abstract

Cereblon (CRBN), the substrate receptor of the CRL4^CRBN^ E3 ubiquitin ligase, is co-opted by thalidomide and related immunomodulatory drugs (IMiDs), cereblon E3 ligase modulators (CELMoDs), and other molecular glues to recruit non-cognate proteins for ubiquitination and degradation. Molecular-glue-induced recognition depends not on binary CRBN–ligand binding alone, but on the geometry and dynamics of the ternary assembly and its emergent CRBN–glue–neosubstrate interface, or neosurface. Experimental structures resolve selected ternary-complex conformations at high resolution but provide limited insight into the conformational heterogeneity and interfacial dynamics of these assemblies in solution. Published molecular dynamics (MD) studies have also used disparate preparation, simulation, and analysis protocols, hindering systematic comparisons across glue chemotypes and neosubstrates. Here, we present the CRBN MD Database, a standardized dynamic atlas comprising 48 experimentally determined complexes containing full-length CRBN and 2 containing the isolated thalidomide-binding domain, each simulated as three independent 500 ns replicas under a unified workflow (150 trajectories, 75 μs). It couples browsable trajectories and consistently defined trajectory analyses of stability, flexibility, correlated motion, ligand-pose persistence, and interfacial interactions with MaSIF-derived per-residue descriptor distance score (DDS) profiles of neosurface complementarity (computed on the experimental starting structures) and a browser-based explorer for unsupervised analysis. Joint analysis of CRBN open–closed geometry and residue-level DDS across the 48 full-length systems resolves five exploratory groups: a dominant canonical closed organization, a second closed organization with an altered neosurface footprint, hinge-divergent open-like conformations, CRBN self-dimers, and a G3BP2 surface-mimicry outlier. Using MD trajectories of three CRBN–WIZ ternary complexes from the database, we further developed geometric design criteria for molecular glues that account for both substituent conformational accessibility and dynamic steric constraints at the interface. From PubChem, we identified 471 analogs sharing the core scaffold and carrying an Ar–O–C linkage at the same position on the aromatic ring, and we ranked them by their geometric compatibility at the dynamic interface. The database thus provides a standardized reference for investigating molecular-glue recognition and for structure-based degrader design informed by conformational dynamics.

## 1. Introduction

Cereblon (CRBN), the substrate receptor of the CRL4^CRBN^ E3 ubiquitin ligase, is a major platform for molecular-glue-mediated protein degradation. Initially identified as a primary target of thalidomide teratogenicity,^[1]^ CRBN was subsequently shown to be redirected by thalidomide and its analogs toward neosubstrates such as IKZF1, establishing that small molecules can reprogram the substrate selectivity of an E3 ligase.^[2, 3]^ Unlike conventional occupancy-driven ligands, molecular glues achieve this by inducing or stabilizing protein–protein interactions that are otherwise weak or absent (**Figure S1**). Thalidomide and related immunomodulatory drugs (IMiDs), cereblon E3 ligase modulators (CELMoDs), and newer glue chemotypes bind a conserved tri-tryptophan pocket within the CRBN thalidomide-binding domain (TBD).^[4, 5]^ Their solvent-exposed moieties reshape the surrounding protein surface to create a composite interface, or neosurface, that supports neosubstrate recruitment.^[2–14]^ Productive degradation, however, requires more than recruitment. The ternary complex must persist long enough to support ubiquitin transfer^[15]^ and must position accessible lysine residues of the neosubstrate within reach of the ubiquitination machinery.^[16, 17]^ Degradation activity therefore depends on ternary-complex cooperativity, geometry, and dynamics, rather than on binary CRBN–glue affinity alone.^[18–21]^ The neosurface is thus an emergent and dynamic property of the complete CRBN–glue–neosubstrate assembly.

Experimental structures have defined the molecular contacts that stabilize individual CRBN ternary complexes,^[6, 8, 9, 12, 22, 23]^ but they capture only selected states within a broader conformational landscape. Nor do they reveal whether interfacial contacts persist, whether the ligand retains its initial pose, or how motions propagate between CRBN and the recruited neosubstrate. These limitations are particularly relevant to CRBN, because changes in its open–closed domain arrangement alter the geometry and accessibility of the substrate-binding surface.^[22]^ Complexes that appear similar in static structures may therefore differ in dynamic behavior, whereas structurally distinct complexes may converge on related interface states. Molecular dynamics (MD) simulations can provide access to these features, but published studies have largely been conducted as isolated case studies using different preparation, simulation, and analysis protocols.^[24–27]^ As a result, differences among reported simulations cannot always be separated confidently from methodological variation, limiting systematic comparisons across glue chemotypes and neosubstrates. Meanwhile, existing molecular-glue and targeted-degrader repositories curate chemical structures, bioactivities, and static structural records without providing standardized all-atom MD trajectories,^[28–31]^ whereas community MD atlases focus on other protein classes rather than CRBN ternary assemblies.^[32–34]^ In addition, neosurfaces are commonly described through static contacts or qualitative structural inspection. A consistently defined, residue-resolved measure of local physicochemical complementarity across CRBN ternary complexes has therefore been lacking.

To address these limitations, we developed the CRBN MD Database as a standardized reference for comparing molecular-glue ternary complexes. The current release covers 48 full-length CRBN ternary complexes and 2 isolated TBD complexes, spanning IMiDs, CELMoDs, and recently reported glue scaffolds. All systems were prepared using a unified automated workflow and simulated as three independent 500 ns replicas, yielding 75 μ s of aggregate sampling. The database connects browsable trajectories and downloadable analysis files with consistently calculated structural, dynamical, and interfacial descriptors, including MaSIF-derived per-residue descriptor distance scores (DDS) computed on the experimental starting structures to characterize local neosurface complementarity. Comparative analysis identifies a recurrent neosurface footprint centered on the tryptophan cage and TBD-pocket rim. Joint exploratory analysis of CRBN open – closed geometry and residue-level DDS fingerprints resolves distinct organizational groups, including two closed modes with different distributions of neosurface complementarity. These observations suggest shared receptor–neosurface organizational patterns across chemically diverse glues.

To further explore how the database can inform molecular-glue design, we used the CRBN–WIZ system to compare substituent motions and variations in available interfacial space across three molecular glues that recruit the same neosubstrate.^[35, 36]^ Substituent conformational fluctuations increased progressively from the core attachment site to the side-chain terminus, yet the substituents did not necessarily occupy all of the sterically available space at the interface. Moreover, even when molecular glues share the same terminal group, the extent to which steric constraints restrict side-chain extension may differ among them. Based on these findings, we developed geometric design criteria that account for both the conformations accessible to a substituent and the dynamic steric constraints at the interface, providing guidance on which parts of a substituent to retain, replace, or extend. From PubChem, we identified 471 analogs retaining the common core and an Ar–O–C linkage at the same position on the aromatic ring. Combining ligand conformational sampling with the ternary-complex MD ensembles, we evaluated the ability of different substituents to approach WIZ without steric clashes and prioritized the candidates accordingly.^[37, 38]^ Overall, the CRBN MD Database provides a unified data and analysis resource for comparing ternary complexes across systems, investigating mechanisms of molecular-glue recognition, and guiding molecular design with dynamic structural information.

## 2. Materials and Methods

### 2.1 System curation

We curated experimentally determined CRBN ternary complexes from the RCSB Protein Data Bank:^[39]^ 48 built on full-length CRBN and 2 on the isolated CRBN thalidomide-binding domain (TBD), comprising 24 X-ray crystal structures and 26 cryo-EM structures spanning 1.80–4.25 Å resolution (Supplementary Table S2). The dataset covers classical IMiDs (thalidomide, lenalidomide, and pomalidomide), CELMoDs (mezigdomide, iberdomide, and cemsidomide), the GSPT1-directed glues CC-885, CC-90009, and GT19630, and more recent chemotypes, including FPFT-2216, the MRT series, the ALV series, DKY709, the WIZ-directed degraders dWIZ-1, WIZ-5, and WIZ-6, the HBS1L degraders TNG961 and TNG-4857, the ALK degrader TRI-611, the HuR degrader dHuR-2, Compound-1 (PDB 9HNE), I-19 (PDB 9Q22), Compound 4 (PDB 10DW), and B11 (PDB 23SR). Chain assignments for CRBN, DDB1, and each neosubstrate were verified against the polymer-entity records of the corresponding PDB entry. Two structures (PDB 7BQU and 7BQV) contain only the isolated TBD (residues 318–426) and lack the N-terminal Lon domain. These systems were retained in the database and included in analyses not requiring the full CRBN architecture, but were excluded from analyses of CRBN open – closed geometry and the associated unsupervised classification. Those analyses therefore comprise the 48 full-length systems.

### 2.2 Structure preparation, parameterization, and molecular dynamics simulations

System construction and simulation setup were automated using PRISM^[40]^ (https://github.com/aib001/prism). Only the CRBN–glue–neosubstrate ternary unit was retained for simulation; DDB1 and other CRL4 scaffold components present in the experimental structures were removed. Protonation states were assigned at pH 7.0. The four cysteines coordinating the structural Zn²⁺ ion—C323, C326, C391, and C394— were modeled in their deprotonated CYM form to preserve tetrahedral coordination. Partial charges for each molecular glue were derived using the two-stage restrained electrostatic potential (RESP) procedure,^[41]^ based on electrostatic potentials calculated at the HF/6-31G* level. Proteins were described using the AMBER ff14SB force field,^[42]^ and molecular glues were parameterized with GAFF2.^[43, 44]^

Each CRBN–glue–neosubstrate assembly was placed in a cubic TIP3P water^[45]^ box with a minimum solute-to-box-edge distance of 1.5 nm. Systems were neutralized and brought to a NaCl concentration of 0.15 M. Simulations were performed using GROMACS 2024.2.^[46, 47]^ A 2 fs integration time step was used, with all bonds involving hydrogen constrained using LINCS.^[48]^ Long-range electrostatics were treated with particle-mesh Ewald summation,^[49]^ using a real-space cutoff of 1.0 nm and a Fourier-grid spacing of 0.12 nm. Lennard–Jones interactions were switched between 0.9 and 1.0 nm and truncated at 1.0 nm.

Each system was energy-minimized by steepest descent until the maximum force was below 100 kJ mol⁻¹ nm⁻¹. This was followed by 500 ps of NVT equilibration with positional restraints of 1,000 kJ mol⁻¹ nm⁻² on heavy atoms and 500 ps of NPT equilibration during which the restraints were gradually released. The temperature was maintained at 310 K using the velocity-rescale thermostat,^[50]^ and the pressure was maintained at 1 atm using the stochastic cell-rescaling (C-rescale) barostat.^[51]^ Three independent 500 ns production simulations were performed for each system. Coordinates were saved every 0.5 ns, producing 1,001 frames per trajectory. The complete dataset comprises 150 trajectories and 75 μs of aggregate sampling.

### 2.3 Trajectory analysis

Each trajectory was analyzed independently, and system-level values are reported as the mean ± standard deviation across the three replicas. The analyses comprised: (i) backbone root-mean-square deviation (RMSD) from the first production frame after rigid-body fitting of CRBN; (ii) per-residue Cα root-mean-square fluctuation (RMSF) for CRBN and the neosubstrate; (iii) dynamic cross-correlation matrices (DCCMs)^[52]^ computed over protein Cα atoms together with the heavy atoms of the molecular glue and of the zinc-coordinating cysteinates for the complete complex and for the CRBN and neosubstrate components, along with community-based decomposition into dynamical domains; (iv) molecular-glue pose stability, measured as the ligand heavy-atom RMSD after CRBN superposition; (v) glue–protein contact frequencies on the CRBN and neosubstrate sides, using a 3.5 Å heavy-atom cutoff; and (vi) buried surface area (BSA) at the ternary interface and its variation among replicas, with BSA computed as

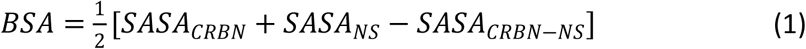

where SASA_CRBN_, SASA_NS_, and SASA_CRBN−NS_ denote the solvent-accessible surface areas of CRBN, the neosubstrate (NS), and the CRBN–NS assembly, respectively, computed with a 1.4 Å probe radius.^[53]^

These measurements form a standardized fingerprint for each complex and are available from the corresponding system page and downloadable analysis files.

### 2.4 MaSIF-derived neosurface scoring

The CRBN–glue composite surface was evaluated on the experimental starting structure of each complex using geometric deep-learning surface descriptors generated by MaSIF and scored with the MaSIF-neosurf interaction-complementarity metric.^[14, 54]^ Opposing interface patches whose centers lay within 1.5 Å were paired, and the resulting descriptor distance score (DDS) was assigned to each CRBN residue by summing the contributions of its constituent surface mesh points:

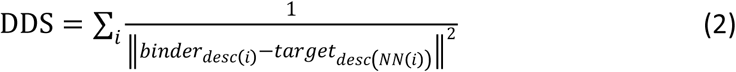

where binder_desc_(*i*) is the MaSIF descriptor vector of interacting patch *i* on the CRBN–glue composite surface, target_desc_(NN(*i*)) is the descriptor vector of its spatially nearest neighbor NN(*i*) on the opposing neosubstrate surface, and ‖·‖² denotes the squared Euclidean distance in descriptor space.

For each residue, the database records the number of contributing points, the summed DDS, and its fraction of the system-wide CRBN DDS total. The complete per-residue profile is stored together with the CRBN-side total DDS, mean DDS, and total number of interface points.

Across the database, 50 CRBN residues had a nonzero DDS in at least one system. Two of these (L368 and A389) were supported by fewer than three surface points in every system in which they appeared and were removed by a coverage filter, because a residue sampled by one or two mesh points contributes a near-constant value that behaves as a standardization artifact rather than as a descriptor. The remaining 48 residues define a fixed-length neosurface fingerprint. For a given system, the value of any residue not represented in its neosurface was set to zero.

### 2.5 CRBN open–closed geometry and unsupervised classification

The CRBN open–closed transition primarily involves a rigid-body displacement of the TBD relative to the Lon domain.^[22]^ We described this motion using four rotation- and translation-invariant geometric features: the Cα distances between residues 104 and 353, residues 104 and 380, and residues 145 and 382, together with the distance between the Lon and TBD Cα centroids. The four geometric descriptors were measured on the equilibrated structure provided for each system. Residue 353 lies within the sensor-loop region, whereas W380 forms part of the tri-tryptophan cage. Domain centroids were calculated using Lon residues 90–315 and TBD residues 318–425. The distance-based description was independently checked by counting interdomain Cα–Cα contacts within 8 Å.

Each of the 48 full-length systems was represented by 78 features covering global stability, conformational flexibility, glue contacts, interface area, DCCM-derived dynamical-domain counts, glue geometry, aggregate DDS, open–closed geometry, and the 48 per-residue DDS values. The default browser-side classification used a focused set of 52 features comprising the four open–closed geometry descriptors and 48 residue-level DDS values. Features were standardized to zero mean and unit variance across the 48 systems before k-means clustering.^[55]^ Principal component analysis (PCA) was used only for two-dimensional visualization.

A five-cluster partition was used as an exploratory representation motivated by the apparent separation of canonical closed, second closed, open-like, self-dimer, and surface-mimicry systems. The silhouette score was used as a diagnostic of cluster separation rather than as evidence for a unique optimal partition.^[56]^ Feature separation was summarized using η², defined as the ratio of between-cluster variance to total variance. Cluster-label recovery was assessed by leave-one-out classification using 1-nearest-neighbor, 3-nearest-neighbor, and nearest-centroid classifiers. These measurements were used to describe cluster separability and were not interpreted as independent estimates of predictive performance.

Clustering and dimensionality reduction were performed entirely in the browser using implementations based on the corresponding scikit-learn algorithms.^[57]^ The interface additionally supports Ward and agglomerative clustering, Gaussian mixture models, spectral clustering, and unsupervised random forests for user-selected feature combinations and cluster numbers. The complete 78-feature table is retained in the database, whereas the manuscript focuses on the 52-feature representation to examine the relationship between CRBN receptor geometry and residue-level neosurface organization.

### 2.6 Database architecture and data records

Each database entry is indexed by a unique PDB accession and contains standardized metadata describing the molecular glue, ligand identifier, neosubstrate, chain assignments, CRBN residue mapping, simulation replicas, and analysis outputs. System-level records include the prepared structure, RMSD and RMSF profiles, ligand RMSD, DCCMs, glue–protein contact tables, interface-area measurements, and MaSIF-derived DDS profiles. These records are accessible through system-specific web pages and downloadable analysis files.

The browser interface supports searching and filtering by PDB accession, molecular glue, and neosubstrate. An interactive classification explorer allows users to select feature groups, clustering methods, and cluster numbers, enabling both reproduction of the default analysis and exploration of alternative representations.

### 2.7 Substituent motions and analog screening at the CRBN–WIZ interface

We selected three CRBN–glue–WIZ ternary complexes containing dWIZ-1 (PDB 8TZX), WIZ-5 (9DJT), and WIZ-6 (9DJX).^[35, 36]^ From each MD trajectory, we extracted one frame every 0.5 ns, superposed the nine heavy atoms of the fused isoindolinone ring system in each frame onto the corresponding atoms of the reference structure, and calculated the RMSF of each selected atom about its own mean position separately for each trajectory.

For each molecular glue, we recorded the position of the terminal methyl carbon in every frame of the first trajectory, designated the sampled position with the most observations within a 1.5 Å radius as *M*, and assessed both steric availability at *M* and the observed occupancy of the region around *M* by the methyl group. After removing the ligand, we placed a carbon probe with a radius of 1.70 Å at *M*. A frame was considered to have sufficient space for the probe if the maximum van der Waals overlap between the probe and any protein heavy atom or structural Zn²⁺ ion did not exceed 0.40 Å.^[58]^ Steric availability was defined as the fraction of frames meeting this criterion, and observed occupancy as the fraction of frames in the original trajectory in which the terminal methyl carbon lay within 1.5 Å of *M*. To assess the local space available to extend the *N*-ethyl group by one carbon, we placed a virtual carbon atom in an anti-staggered conformation and recalculated its position in each frame from the orientation of the ethyl group. **Supplementary Method S1** describes the calculations for intramolecular distance fluctuations and the extension probe.

A substructure search of a PubChem^[59]^ subset comprising 805,528 records related to cyclic imides, followed by stereochemical filtering and removal of duplicate structures, yielded 471 candidate analogs and 3 known molecular glues as controls (**Supplementary Table S1**). For each molecule, we then used two different random seeds to generate two conformer sets, each containing up to 24 conformers. For each conformer, we superposed the nine heavy atoms of the fused ring system and the oxygen atom at the designated substitution site onto the corresponding ligand atoms in each of the three parent complexes. From the MD trajectories of each system, we extracted one frame every 2.5 ns, yielding 201 frames per trajectory. For each conformer set, we sequentially selected up to three complementary poses to increase the number of qualifying frames covered in the first trajectory of each system and then evaluated their geometric coverage in the second and third trajectories. A frame was considered geometrically compatible if at least one preselected pose had a maximum van der Waals overlap of no more than 0.40 Å and placed at least one substituent heavy atom within 4.5 Å of a WIZ heavy atom. Geometric coverage was defined as the fraction of all evaluated frames meeting these criteria. For each of the four pairings of the two ligand conformer sets with the two evaluation trajectories, we calculated the equally weighted mean geometric coverage across the three systems, defined the lowest of these four means as the minimum geometric coverage, and ranked the candidate analogs in descending order of this value (**Supplementary Method S2**).

## 3. Results and Discussion

### 3.1 A residue-aligned resource of 50 CRBN ternary complexes

The current release contains 50 experimentally determined CRBN ternary complexes, each prepared, simulated, and analyzed using the same workflow and indexed by its PDB accession (**Figure 1A**). All residue-level quantities are mapped to a common CRBN sequence frame, allowing direct comparison across systems regardless of substrate identity, deposited chain labels, or assembly composition. Entries are organized around the receptor, the glue, and the neosubstrate and can be retrieved by receptor state, chemical scaffold, or substrate class.

**Figure 1.**
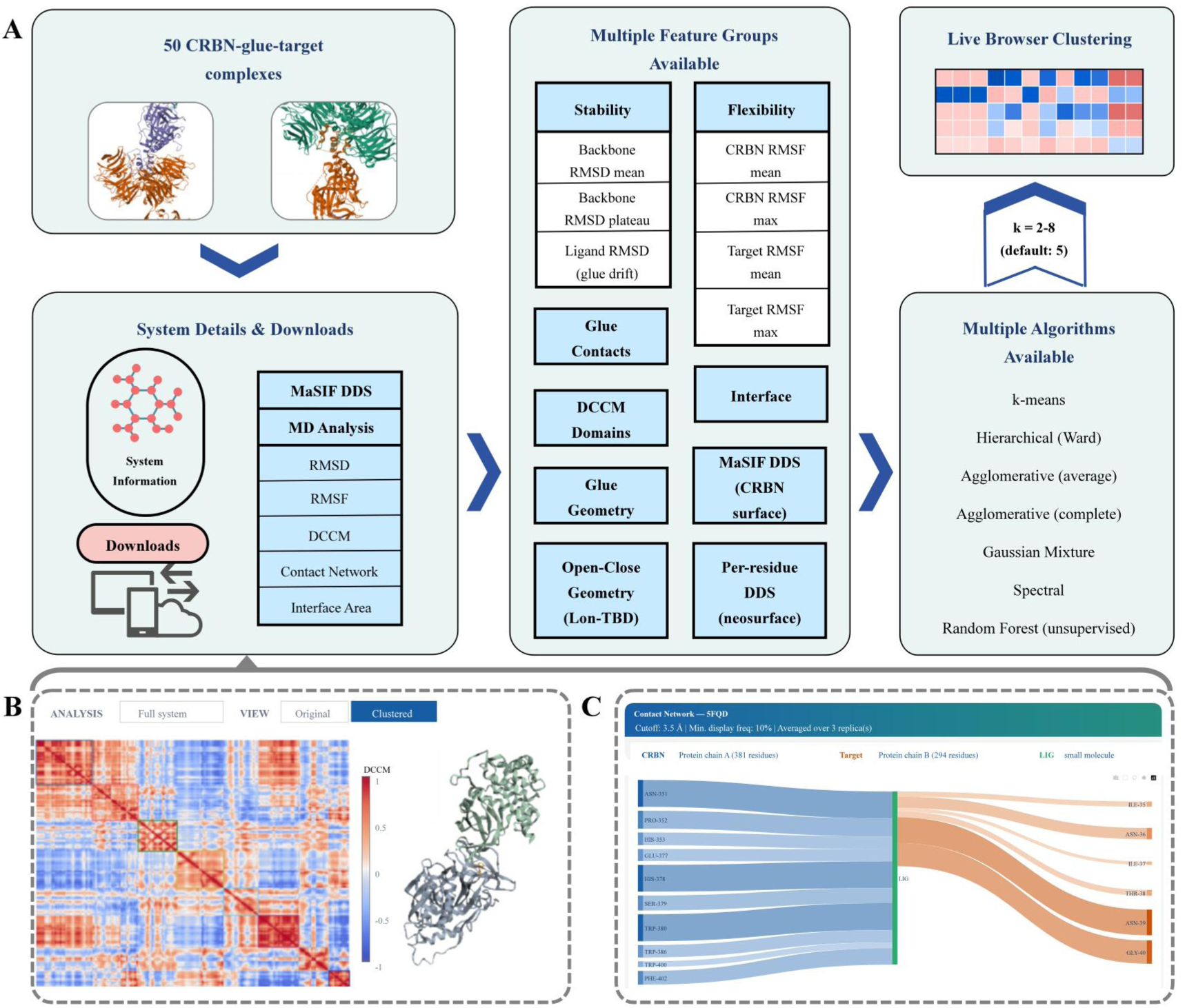
Architecture and web interface of the CRBN MD Database. **(A)** Organization of the 50 CRBN–glue–neosubstrate systems and their associated metadata, trajectories, precomputed analyses, and downloadable files, together with an overview of the feature groups and clustering algorithms available in the interactive explorer. **(B,C)** Representative system page showing a dynamic cross-correlation matrix, interactive three-dimensional structure viewer, and ternary-interface contact network.

The collection spans classical IMiDs, CELMoDs, the CC-series compounds, and several recently reported glue chemotypes (**Supplementary Table S2**). It includes canonical Cys₂–His₂ zinc-finger neosubstrates (such as IKZF1–3, SALL4, ZNF692, and WIZ), GSPT1, and CK1α, as well as non-canonical substrates such as PDE6D, PPIL4, NEK7, VAV1, mTOR, ALK, KAT2A/GCN5, HBS1L, CDK2, HuR/ELAVL1, and G3BP2. Two MRT-31619-stabilized CRBN self-dimers provide a distinct mode of glue-induced association.^[60]^ Several glue–substrate combinations are represented by multiple structures, enabling comparison of closely related complexes rather than reducing each chemotype to a single structure.

Each entry provides an equilibrated structure, the production trajectories, and standardized analyses—RMSD, per-residue Cα RMSF, dynamic cross-correlation, interfacial contacts, buried surface area, and MaSIF-derived DDS (**Figure 1B,C**). These data can be inspected in the browser or downloaded for further analysis.

### 3.2 Standardized simulations provide locally stable reference ensembles

To assess whether the standardized simulations provided suitable reference ensembles, we examined global structural stability, the spatial distribution of conformational flexibility, correlated motions within the complex, and retention of the crystallographic ligand pose. Figure 2 illustrates these analyses using the lenalidomide–CK1α complex (PDB 5FQD).

**Figure 2.**
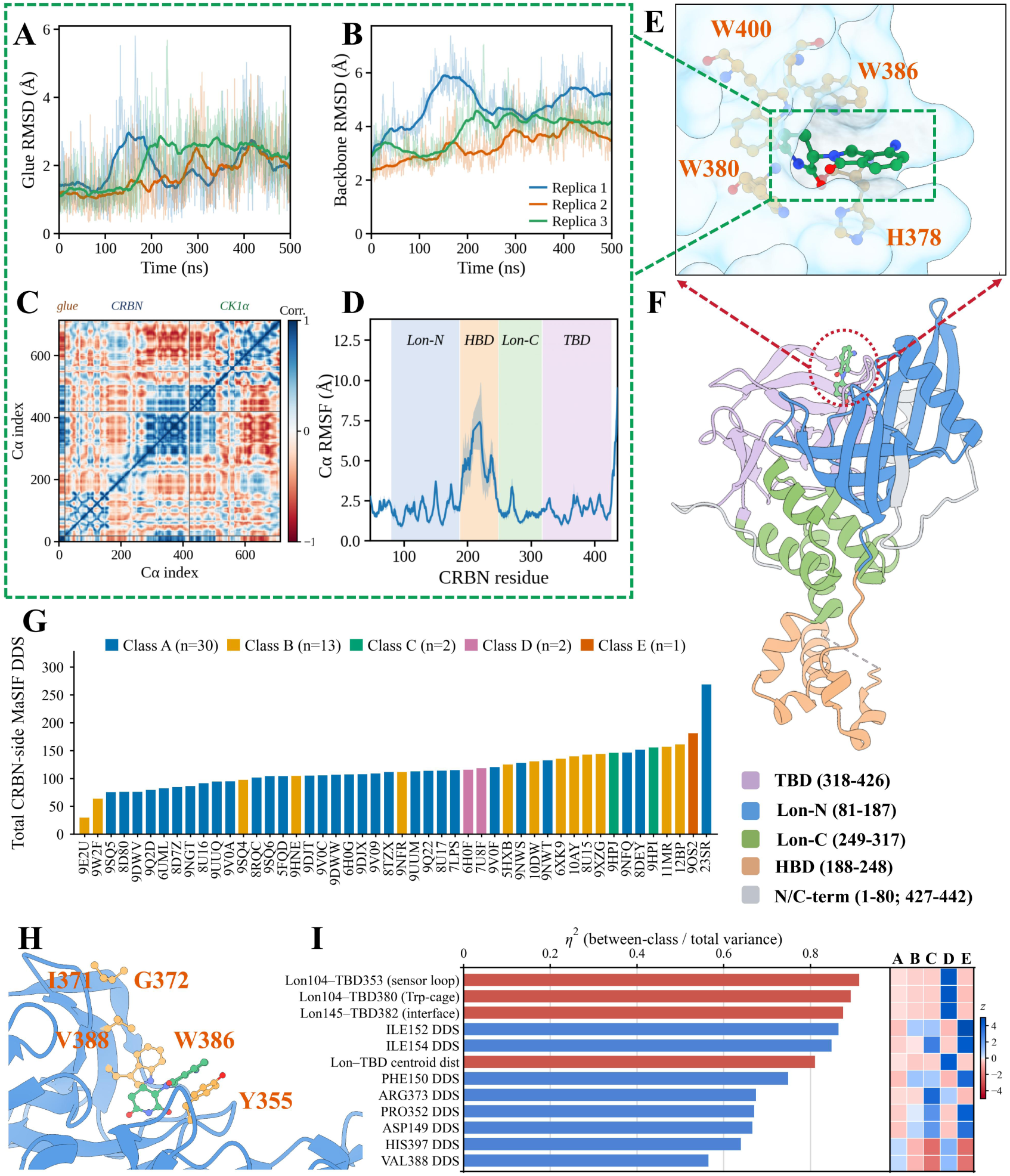
Representative MD analysis of the CRBN–glue–neosubstrate ternary complex, CRBN neosurface complementarity across the database, and browser-side exploratory classification of CRBN molecular-glue ternary complexes. **(A)** Ligand heavy-atom RMSD after CRBN alignment. **(B)** Backbone RMSD for three independent 500 ns replicas after CRBN alignment. **(C)** Dynamic cross-correlation matrix across the ternary complex, computed over protein Cα atoms, the 19 heavy atoms of lenalidomide, and the heavy atoms of the four zinc-coordinating cysteinates (714 selected atoms in total). Blocks are delimited at the glue–CRBN and CRBN–CK1α boundaries. **(D)** Per-residue Cα RMSF of CRBN, annotated by domain. **(E)** Close-up of the CRBN–glue binding pocket with pocket residues H378, W380, W386, and W400. **(F)** Overall CRBN structure colored by domain. **(G)** Total CRBN-side DDS across systems, colored according to the five exploratory clustering classes. Total DDS should be interpreted as a proxy for surface complementarity and may be influenced by interface area and the number of contributing surface points. **(H)** Spatial distribution of the five highest-ranked CRBN residues of 5FQD by DDS: W386, V388, I371, G372, and Y355. **(I)** Feature-importance ranking based on the ratio of between-class variance to total variance (left) and per-class z-score heatmap of representative discriminating features (right) in the default 52-feature clustering view combining open–closed geometry with DDS (k = 5).

The backbone RMSD showed replica-dependent fluctuations over the 500 ns simulations, with the smoothed profiles spanning approximately 2.5–6 Å (**Figure 2B**). Across the database, plateau values were typically 2.5–4.5 Å, with no evident large-scale drift or partial dissociation over the simulated timescale. These observations do not establish global conformational convergence, but they indicate that the trajectories provide locally stable ensembles around the experimentally determined ternary structures.

CRBN flexibility was spatially heterogeneous (**Figures 2D and 2F**). The Lon-N core and the structured center of the TBD generally remained below 2.0 Å RMSF, whereas the helical bundle domain (HBD) and selected loops surrounding the TBD pocket showed larger fluctuations. These mobile regions overlap with elements involved in CRBN interdomain rearrangement and were frequently among the most flexible regions across the dataset.^[22]^ The simulations therefore retained localized motion in regions relevant to receptor geometry while preserving the overall ternary assembly.

The DCCM of the 5FQD complex resolved broad blocks corresponding to CRBN and CK1α (**Figure 2C**). Positive correlations dominated within individual components, whereas structured positive and negative correlations occurred across the CRBN–CK1α interface. These patterns describe coordinated relative motion within the assembled complex but are not, by themselves, evidence of a specific allosteric pathway.

Lenalidomide retained its initial binding mode across all three replicas, with a heavy-atom RMSD of approximately 2–3 Å after CRBN superposition (**Figures 2A and 2E**). Across the database, ligand RMSDs were generally 1.5 – 2.5 Å, and no ligand dissociated from its pocket. These locally stable ensembles support comparative analysis of receptor dynamics and neosurface organization.

### 3.3 CRBN neosurface hotspots and exploratory classification

Using a common CRBN residue mapping, we compared per-residue MaSIF DDS profiles computed on the experimental starting structures, which describe the local geometric and physicochemical complementarity of the CRBN neosurface. Because the same mapping and scoring procedure was applied consistently across all systems, the resulting residue-level DDS profiles provide a common basis for comparing neosurface organization across glue chemotypes and neosubstrates.

Within an individual system, the residue ranking behaved as expected (**Figures 2H**, **3B, and S2**; PDB 5FQD). The top CRBN contributors were W386 (∼11), V388 (∼10), I371 (∼8), G372 (∼7), and Y355 (∼6.5). These residues form the tryptophan cage and the immediately adjacent floor of the TBD pocket and have been genetically implicated as drivers of IMiD-dependent substrate recruitment.^[1, 4, 5, 8, 61]^ A longer tail of residues—including H353, H357, H397, W400, R373, Q390, L370, N351, and N369— decorates the rim of the same pocket and contributes secondary complementarity.

**Figure 3.**
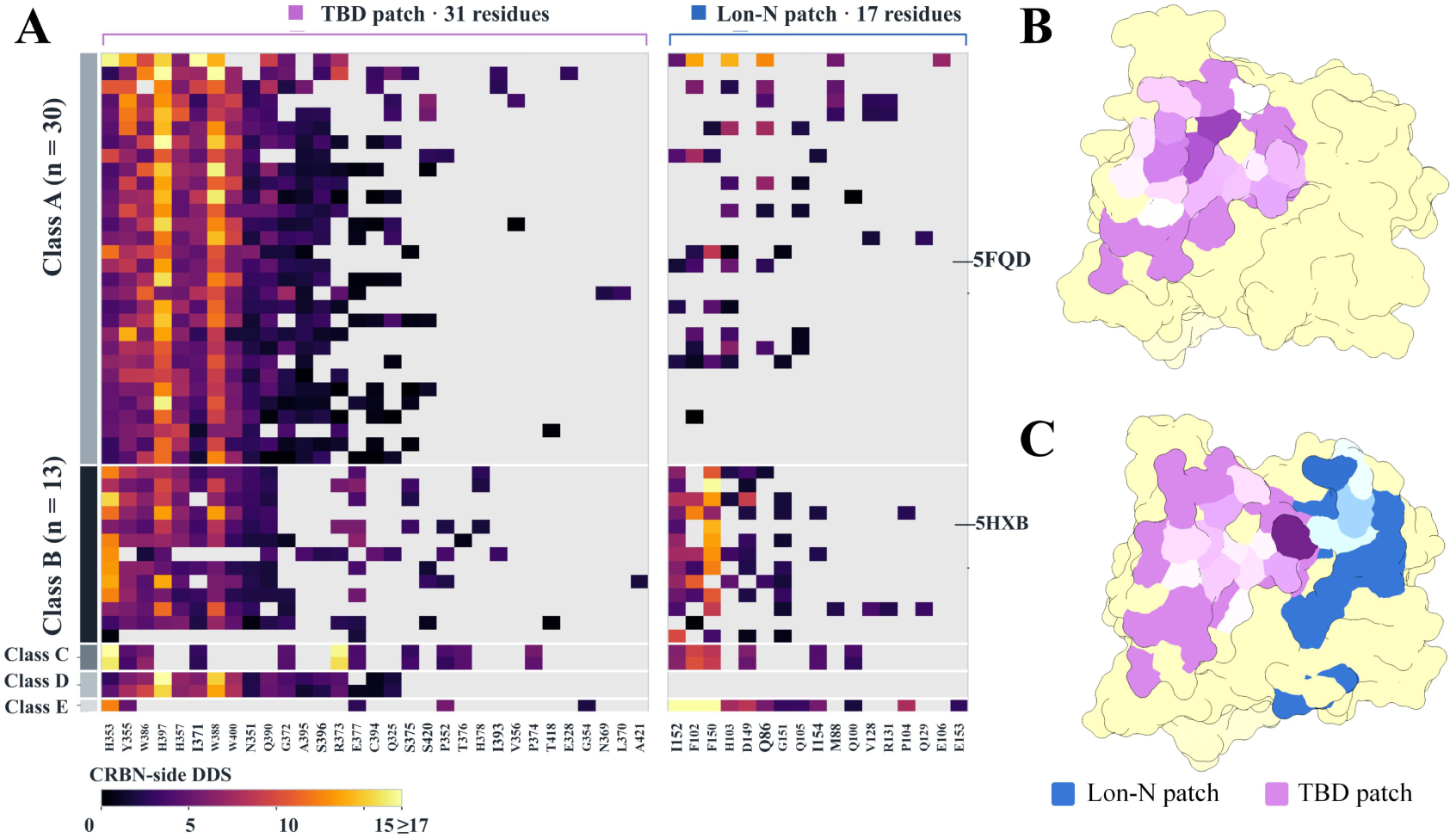
Class-specific distribution of CRBN-side neosurface complementarity. **(A)** Heatmap of residue-level CRBN-side descriptor distance scores (DDS) across the 48 full-length ternary complexes, grouped according to the five exploratory classes. Residues are separated into the TBD patch (31 residues) and Lon-N patch (17 residues); gray cells indicate residues without a detectable DDS contribution. **(B,C)** Surface mapping of residue-level DDS for representative Class A and Class B complexes, respectively: **(B)** 5FQD and **(C)** 5HXB. Residues contributing to the TBD and Lon-N neosurface patches are shown in purple and blue, respectively.

Across the 48 full-length systems, approximately 10 TBD-lid residues spanning positions 353–400 contributed to the neosurface in nearly every complex, whereas peripheral residues appeared sporadically (**Figure 3A**). The tryptophan-cage and TBD-rim core was broadly reused across glue chemotypes, with differences arising mainly from the strength and distribution of residue-level contributions rather than from the identities of the contributing residues.

By contrast, total neosurface complementarity varied substantially among systems (**Figure 2G**). Total CRBN-side DDS spanned nearly an order of magnitude, from approximately 30 in 9E2U to 270 in 23SR, with most systems falling between approximately 80 and 155. To examine how this variation relates to receptor geometry and neosurface organization, we applied the default 52-feature representation described in Section 2.5. K-means clustering with k = 5 yielded five exploratory groups, indicated by the bar colors in Figure 2G.

**Class A (n = 30, blue)** was the dominant class, containing the canonical IMiD and IMiD-like systems together with most small zinc-finger and short-degron neosubstrates; these complexes showed moderate total DDS and a fingerprint centered on the W386, V388, and H353 core, representing the canonical closed CRBN–glue–neosubstrate mode. **Class B (n = 13, orange)** represents a second closed mode that differs from Class A not in receptor geometry (all four open–closed descriptors, z ≈ −0.3) but in where the neosurface forms: DDS weight shifts from the TBD core (H397, V388; z ≈ −0.7) toward the Lon-domain rim and sensor loop (F150, z = +0.90; I152, z = +0.73; D149, z = +0.51; **Figure 3C**). This class is dominated by large folded neosubstrates — GSPT1, HBS1L, KAT2A, ALK, VAV1, and HuR (Supplementary Table S2)—which contact a wider, more peripheral CRBN surface than a single zinc finger can; three zinc-finger or short-degron systems also fall into Class B, showing that the class is defined by the position of the neosurface rather than by neosubstrate size.

The three minor classes contain one or two systems each. **Class C (n = 2, green; 9HPI, 9HPJ)** comprises the MRT-31619-stabilized CRBN self-dimers,^[60]^ whose broadened DDS profiles likely reflect complementarity contributed by the second CRBN copy outside the canonical TBD lid. **Class D (n = 2, purple; 6H0F, 7U8F)** is an open-like, hinge-divergent class defined primarily by divergent Lon–TBD geometry in the deposited structures, with DDS weight redistributed toward the H353, I371, and G372 region. Because the geometric and neosurface descriptors are measured independently, their covariation here indicates that receptor geometry and neosurface presentation are coupled in the experimental assemblies rather than reflecting a shared derivation. **Class E (n = 1, red; 9OS2)** is a single G3BP2 surface-mimicry outlier^[12]^ with a large total CRBN-side DDS (∼181) and an idiosyncratic fingerprint; because total DDS is influenced by interface area and surface-point counts, we interpret this entry as a candidate for mechanistic follow-up rather than as evidence of stronger degradation activity.

The front end provides interactive access to this analysis (**Figure 1A**): users can combine structure- and trajectory-derived feature groups, choose the clustering algorithm and cluster number, and reproduce the default partition or explore alternative representations. Feature separation measured by η ² (**Figure 2I, left**) identified the four open–closed geometry descriptors as the dominant discriminators, with secondary contributions from neosurface hotspot residues. The per-class z-score heatmap (**Figure 2I, right**) summarizes these differences, including the distinction between canonical closed Class A and the second closed Class B, whose DDS weight shifts from the TBD core toward the Lon-domain rim. Together, the conserved hotspot and exploratory five-class organization provide a structural reference for comparing molecular-glue systems and selecting representative complexes for mechanistic study.

### 3.4 Dynamics-informed substituent design and geometric compatibility screening in the CRBN–WIZ system

#### 3.4.1 Dynamics-based guidelines for substituent modification

The preceding analyses showed that the tri-tryptophan pocket contributed substantially to neosurface complementarity across CRBN ternary complexes, whereas the contributions of peripheral residues varied among systems. This suggests that modifying neosubstrate-facing substituents could tune the properties of the protein–protein interaction surface while preserving the anchoring mode of the molecular glue. The space a substituent can occupy, however, depends on both its own conformational freedom and the motions of the surrounding proteins. Examining how a substituent changes conformation and how the available interfacial space varies over time can therefore help identify structural features to retain, potential sites for modification, and room for extension.

To this end, we selected the CRBN–WIZ system from the CRBN MD Database and examined the positional stability and orientational changes of different parts of each substituent once the molecular glue was anchored. This system comprises three molecular glues (dWIZ-1, WIZ-5, and WIZ-6), all of which can mediate the recruitment of the seventh zinc-finger domain of WIZ (ZF7) by CRBN.^[35, 36]^ All three share the same glutarimide–isoindolinone core, and each carries a side chain linked to the core via an aryl ether bond, with an ethyl group on the cyclic amine nitrogen, allowing us to compare the motions of corresponding substituents in the same neosubstrate environment.

After superposing the fused rings of the isoindolinone core, we found that RMSF increased stepwise across the five positions examined, from the aryl ether oxygen to the terminal methyl carbon, in all nine trajectories (**Figure 4A**). Across the three molecular glues, the mean RMSF values for the ether oxygen and the terminal methyl carbon were 0.18–0.20 Å and 2.36–3.67 Å, respectively. Distances from the terminal methyl carbon to individual atoms of the fused core rings also fluctuated more widely (**Supplementary Table S3**), indicating that intramolecular conformational changes contribute to the motion of the terminus. When designing analogs, one could therefore retain the relatively stable aryl ether attachment site and preferentially modify the substituent on the cyclic amine nitrogen.

**Figure 4.**
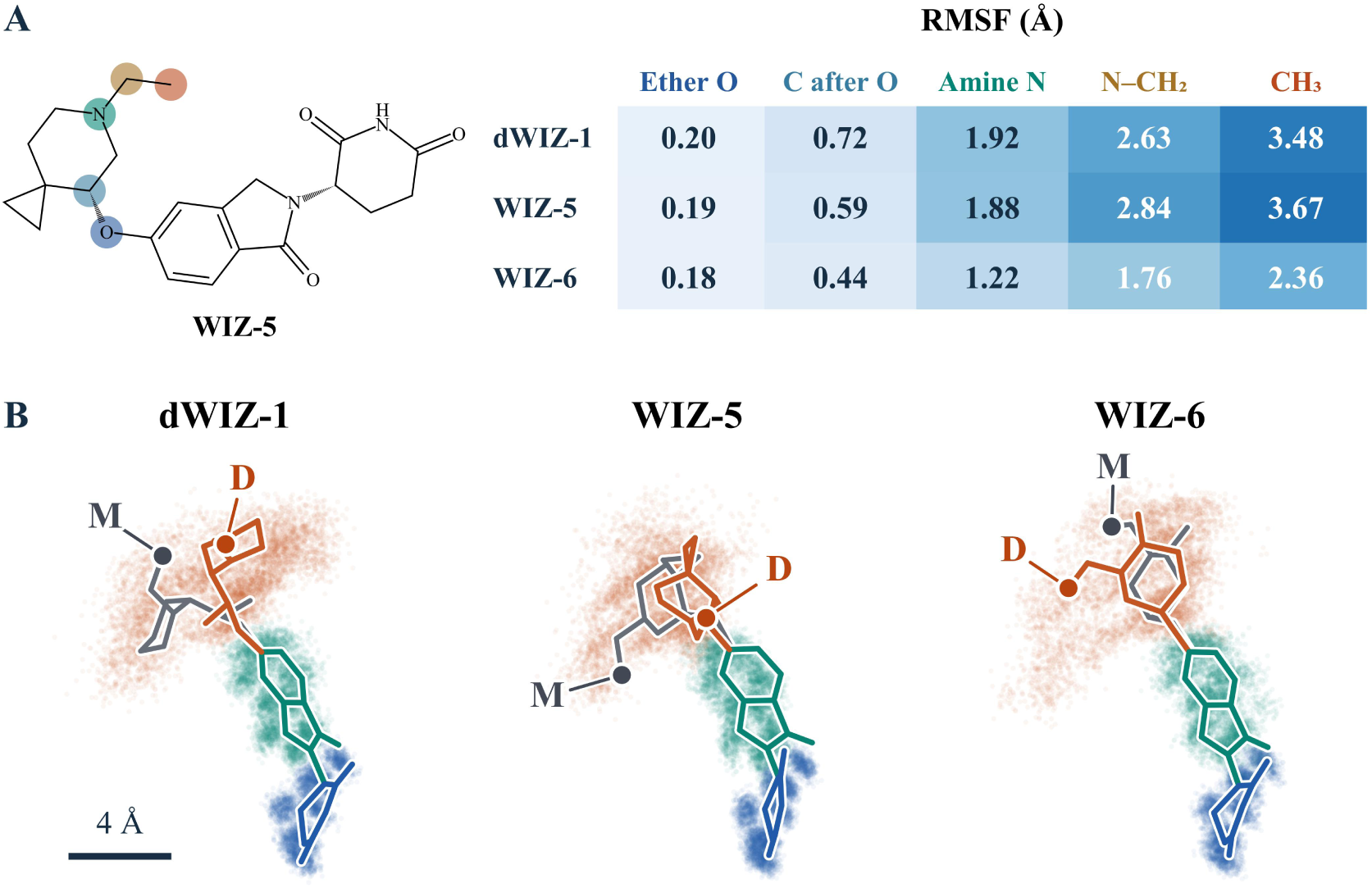
Side-chain motions and spatial distribution of terminal methyl groups in molecular glues bound within CRBN–WIZ ternary complexes. **(A)** Structure of WIZ-5 highlighting the five corresponding substituent atoms and heatmap showing their mean root-mean-square fluctuations (RMSF) across dWIZ-1, WIZ-5, and WIZ-6. **(B)** Conformational distributions of the three molecular glues in the MD simulations. The point clouds show heavy-atom positions across the three trajectories, with the anchoring, proximal, and extension regions shown in blue, green, and orange, respectively. *D* and *M* denote the position of the terminal methyl carbon in the PDB structure and the position of its highest local density in the first trajectory, respectively.

To further examine the spatial distribution of the flexible terminus, we defined *M* as the position of highest local density for the terminal methyl carbon in the first simulation trajectory (**Figure 4B**) and assessed both steric availability at *M* and the observed occupancy of the region around *M* by the terminal methyl carbon. In WIZ-6, for example, *M* lies on the WIZ side of the interface, near T871. Across the three trajectories, sufficient space was available at *M* to accommodate a carbon atom in 92.6%, 94.9%, and 96.4% of frames, respectively, whereas the terminal methyl carbon resided within 1.5 Å of *M* in 55.7%, 8.3%, and 52.4% of frames, respectively (**Supplementary Table S4**). Although steric availability at *M* was high in all three trajectories, the observed occupancy of this region by the terminal methyl group varied considerably, suggesting that treating a frequently occupied position from a single trajectory as a fixed spatial constraint may limit the identification of other plausible conformations.

Finally, we examined the space available for extending the side chains of the molecular glues. Using the observed orientation of the ethyl group in each frame, we placed a virtual carbon atom at its terminus in an anti-staggered conformation and calculated the fraction of frames in which this virtual atom avoided appreciable steric clashes with the surrounding proteins. Mean steric availability for the additional carbon atom was highest for WIZ-5 (87.7%), where occlusion arose mainly from S375 and R373 of CRBN. For dWIZ-1, mean steric availability was only 57.1%, with occlusion arising primarily from residues such as L869 and C878 of WIZ and H353 of CRBN. For WIZ-6, mean steric availability was 77.0%, and the occluding residues included L869 of WIZ and R373 of CRBN (**Supplementary Table S4**). These results indicate that even when molecular glues share the same terminal substituent, the design of side-chain extensions should account for the conformational properties of each glue and its dynamic interfacial environment.

From our analysis of the dynamics of these CRBN–WIZ ternary complexes, we propose three guidelines for designing molecular-glue substituents. First, while preserving the anchoring mode of the molecular glue, one can preferentially retain core attachment sites that show little motion and prioritize terminal groups with greater conformational freedom for modification. Second, when determining substituent orientation, one should consider conformations sampled across multiple independent trajectories to avoid imposing overly restrictive spatial constraints based on a single conformation or a frequently occupied local position. Finally, each proposed substituent extension should be evaluated separately for each system to determine whether room exists for the additional group, taking into account both conformational changes in the side chain itself and dynamic steric constraints imposed by the surrounding proteins. These analyses illustrate how the CRBN MD Database can help identify potential modification sites, assess substituent conformational distributions, and guide the structural optimization of molecular glues.

#### 3.4.2 Analog screening using dynamics-based criteria

To further assess the utility of these dynamics-based design criteria for prioritizing molecular-glue analogs, we screened PubChem and identified 471 candidate analogs retaining the common glutarimide–isoindolinone core and an Ar–O–C linkage at the same position on the aromatic ring (**Section 2.7**), with complete structural information provided in Supplementary Data S1. Following the design guidelines proposed in Section 3.4.1, we quantified geometric coverage as the fraction of trajectory frames in which a substituent could approach WIZ without appreciable steric clashes. We then ranked the analogs by their minimum geometric coverage across combinations of ligand conformer sets and MD trajectories to prioritize substituents that consistently fit the dynamic interface under different sampling conditions.

The minimum geometric coverage values for the three known molecular glues dWIZ-1, WIZ-5, and WIZ-6 were 69.7%, 69.2%, and 80.4%, respectively—all falling within the top quartile of the score distribution for the candidate library (**Figure 5A** and **Supplementary Table S5**). This indicates that these dynamics-based geometric criteria capture some aspects of the structural compatibility of known molecular glues with the CRBN–WIZ interface. The 14 highest-ranked candidate analogs had minimum geometric coverage values ranging from 85.7% to 95.9% and featured diverse substituents, including linear aliphatic chains, nitrogen-containing heterocycles, and aromatic rings (**Figure 5B**, **Figure S3**, and **Supplementary Table S5**). Even small changes in side-chain length may affect how well a substituent fits the dynamic interface, as illustrated by the 3-aminopropyl ether (CID 163393716) and the 4-aminobutyl ether (CID 163393678), which share the same terminal amino group but had minimum geometric coverage values of 90.9% and 95.9%, respectively. This suggests that adjusting side-chain length appropriately may help a substituent approach WIZ while avoiding steric clashes.

**Figure 5.**
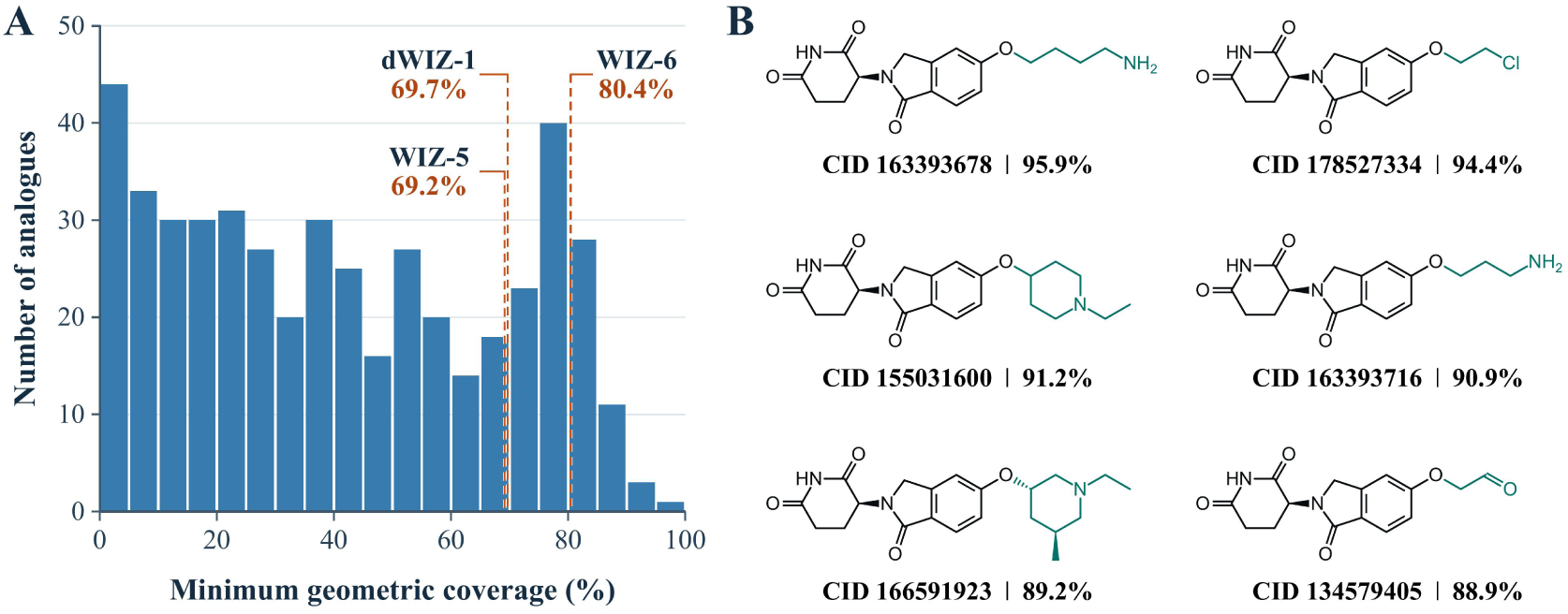
Distribution of minimum geometric coverage among candidate analogs and structures of the six highest-ranked compounds in the screen against the dynamic CRBN–WIZ interface. **(A)** Distribution of minimum geometric coverage among the 471 candidate analogs. **(B)** The six highest-ranked candidate analogs.

These results illustrate how dynamic structural information from the CRBN MD Database can guide the replacement and extension of distal substituents and the geometric prioritization of candidate analogs while preserving the key core structure and attachment site. Because the three known WIZ glues were evaluated on MD ensembles generated from their own parent ternary complexes and the screen applies purely steric and proximity criteria without binding free-energy estimation or medicinal-chemistry reactivity filtering, these rankings should be viewed as a geometric compatibility filter rather than a prospective prediction of potency. Whether any screened analogs promote WIZ recruitment by CRBN and induce WIZ degradation remains to be established experimentally.

## 4. Conclusion

We present the CRBN MD Database, a comprehensive and uniformly processed MD resource for CRBN molecular-glue ternary complexes. By integrating 50 experimentally determined CRBN–glue–neosubstrate assemblies into a standardized simulation and analysis pipeline, the database enables systematic comparison of conformational dynamics, interface organization, and neosurface properties across diverse molecular-glue chemotypes and recruited targets. Together with the accompanying analytical framework and open-source code, it provides a reusable platform for investigating the dynamic basis of molecular-glue-mediated protein degradation.

Comparative analysis of the current dataset identifies CRBN receptor geometry and glue-induced neosurface complementarity as two complementary dimensions of ternary-complex organization. Despite substantial chemical and substrate diversity, the complexes fall into a small number of exploratory groups: canonical closed assemblies, a second closed organization with neosurface complementarity redistributed toward the Lon-domain rim, hinge-divergent open-like conformations, CRBN self-dimers, and a distinct G3BP2 surface-mimicry outlier. Chemically distinct glues can therefore engage related CRBN regions while exhibiting different receptor geometries and patterns of local complementarity. These observations suggest that molecular-glue recognition may not be fully captured by static ternary-complex architecture and should also be examined in terms of neosurface organization within dynamic ensembles.

We also used MD trajectories from the CRBN MD Database to examine substituent motions and variations in available interfacial space in three CRBN–WIZ ternary complexes. Substituent conformational fluctuations increased progressively from the core attachment site to the side-chain terminus, yet the substituents did not necessarily occupy all of the sterically available space at the interface. Based on these findings, we developed geometric design criteria that account for both the conformations accessible to a substituent and the dynamic steric constraints at the interface, and we applied these criteria to screen and rank candidate analogs by dynamic geometric compatibility, illustrating the utility of the database for the structural optimization of molecular glues.

In summary, by integrating standardized MD simulations, residue-level descriptors of neosurface complementarity, and interactive comparative analysis, the CRBN MD Database enables systematic comparison of the dynamics and interfacial organization of molecular-glue ternary complexes. The resource helps reveal both shared and system-specific features of molecular-glue recognition and supports the use of conformational dynamics to guide substituent modification, candidate screening, and prioritization, providing a foundation for deeper mechanistic insight and for the dynamics-informed design of molecular glues and degraders.

## Supporting information

Supplemental Tables and Figures, and will be used for the link to the file on the preprint site.

## ASSOCIATED CONTENT

## Supporting Information

Inventory of molecular-glue systems in the CRBN MD Database; CRBN domain architecture and molecular-glue-induced neosubstrate degradation schematic; residue-level DDS ranking for the 5FQD complex; analysis of substituent dynamics and steric availability at the CRBN–WIZ interface; analog library construction and screening by minimum geometric coverage; trajectory-specific measurements; and structures and geometric coverage scores of the 14 highest-ranked analogs (DOCX). Complete structural identifiers, qualifying frame counts, and minimum geometric coverage scores for all 474 screened compounds (Supplementary Data S1, CSV).

## Data Availability

The CRBN MD Database is available at: https://crbn-md-database.com

## AUTHOR INFORMATION

## Authors

**Xiyuan Mao** - *Future Learning Center, Institute of Quantitative Biology, College of Life Sciences, Zhejiang University, Hangzhou 310058, China*;

**Zhaoqi Shi** - *Future Learning Center, Institute of Quantitative Biology, College of Life Sciences, Zhejiang University, Hangzhou 310058, China*;

**Mingyu Xu** - *Institute of Quantitative Biology, College of Life Sciences, Zhejiang University, Hangzhou 310058, China*;

## Author Contributions

X.M. and Z.S. contributed equally and are co-first authors (listed in no particular order). X.M. and Z.S. designed and built the database, the PRISM pipeline runs and the machine-learning classification, and prepared the figures. M.X. contributed to data curation and analysis. Z.Y. conceived and supervised the study and is the corresponding author. X.M., Z.S. and Z.Y. co-wrote the paper. All authors read and approved the manuscript.

## Notes

The authors declare no competing financial interests.

## References

[1] Ito, T.; Ando, H.; Suzuki, T.; Ogura, T.; Hotta, K.; Imamura, Y.; Yamaguchi, Y.; Handa, H. Identification of a Primary Target of Thalidomide Teratogenicity. Science 2010, 327 (5971), 1345–1350. 10.1126/science.1177319.

[2] Krönke, J.; Udeshi, N. D.; Narla, A.; Grauman, P.; Hurst, S. N.; McConkey, M.; Svinkina, T.; Heckl, D.; Comer, E.; Li, X.;, et al. Lenalidomide Causes Selective Degradation of IKZF1 and IKZF3 in Multiple Myeloma Cells. Science 2014, 343 (6168), 301 – 305. 10.1126/science.1244851.

[3] Lu, G.; Middleton, R. E.; Sun, H.; Naniong, M.; Ott, C. J.; Mitsiades, C. S.; Wong, K.-K.; Bradner, J. E.; Kaelin, W. G., Jr. The Myeloma Drug Lenalidomide Promotes the Cereblon-Dependent Destruction of Ikaros Proteins. Science 2014, 343 (6168), 305 – 309. 10.1126/science.1244917.

[4] Fischer, E. S.; Böhm, K.; Lydeard, J. R.; Yang, H.; Stadler, M. B.; Cavadini, S.; Nagel, J.; Serluca, F.; Acker, V.; Lingaraju, G. M.;, et al. Structure of the DDB1–CRBN E3 Ubiquitin Ligase in Complex with Thalidomide. Nature 2014, 512 (7512), 49–53. 10.1038/nature13527.

[5] Chamberlain, P. P.; Lopez-Girona, A.; Miller, K.; Carmel, G.; Pagarigan, B.; Chie-Leon, B.; Rychak, E.; Corral, L. G.; Ren, Y. J.; Wang, M.;, et al. Structure of the Human Cereblon–DDB1– Lenalidomide Complex Reveals Basis for Responsiveness to Thalidomide Analogs. Nat. Struct. Mol. Biol. 2014, 21 (9), 803–809. 10.1038/nsmb.2874.

[6] Sievers, Q. L.; Petzold, G.; Bunker, R. D.; Renneville, A.; Słabicki, M.; Liddicoat, B. J.; Abdulrahman, W.; Mikkelsen, T.; Ebert, B. L.; Thomä, N. H. Defining the Human C2H2 Zinc Finger Degrome Targeted by Thalidomide Analogs through CRBN. Science 2018, 362 (6414), eaat0572. 10.1126/science.aat0572.

[7] Schreiber, S. L. The Rise of Molecular Glues. Cell 2021, 184 (1), 3 – 9. 10.1016/j.cell.2020.12.020.

[8] Petzold, G.; Fischer, E. S.; Thomä, N. H. Structural Basis of Lenalidomide-Induced CK1 α Degradation by the CRL4CRBN Ubiquitin Ligase. Nature 2016, 532 (7597), 127 – 130. 10.1038/nature16979.

[9] Matyskiela, M. E.; Lu, G.; Ito, T.; Pagarigan, B.; Lu, C.-C.; Miller, K.; Fang, W.; Wang, N.-Y.; Nguyen, D.; Houston, J.;, et al. A Novel Cereblon Modulator Recruits GSPT1 to the CRL4CRBN Ubiquitin Ligase. Nature 2016, 535 (7611), 252–257. 10.1038/nature18611.

[10] Donovan, K. A.; An, J.; Nowak, R. P.; Yuan, J. C.; Fink, E. C.; Berry, B. C.; Ebert, B. L.; Fischer, E. S. Thalidomide Promotes Degradation of SALL4, a Transcription Factor Implicated in Duane Radial Ray Syndrome. eLife 2018, 7, e38430. 10.7554/eLife.38430.

[11] Matyskiela, M. E.; Couto, S.; Zheng, X.; Lu, G.; Hui, J.; Stamp, K.; Drew, C.; Ren, Y.; Wang, M.; Carpenter, A.;, et al. SALL4 Mediates Teratogenicity as a Thalidomide-Dependent Cereblon Substrate. Nat. Chem. Biol. 2018, 14 (10), 981 – 987. 10.1038/s41589-018-0129-x.

[12] Annunziato, S.; Quan, C.; Donckele, E. J.; Lamberto, I.; Bunker, R. D.; Zlotosch, M.; Schwander, L.; Murthy, A.; Wiedmer, L.; Staehly, C.;, et al. Cereblon Induces G3BP2 Neosubstrate Degradation Using Molecular Surface Mimicry. Nat. Struct. Mol. Biol. 2026, 33 (3), 479–487. 10.1038/s41594-025-01738-8.

[13] Kozicka, Z.; Thomä, N. H. Haven’t Got a Glue: Protein Surface Variation for the Design of Molecular Glue Degraders. Cell Chem. Biol. 2021, 28 (7), 1032 – 1047. 10.1016/j.chembiol.2021.04.009.

[14] Marchand, A.; Buckley, S.; Schneuing, A.; Pacesa, M.; Elia, M.; Gainza, P.; Elizarova, E.; Neeser, R. M.; Lee, P.-W.; Reymond, L.;, et al. Targeting Protein– Ligand Neosurfaces with a Generalizable Deep Learning Tool. Nature 2025, 639 (8054), 522 – 531. 10.1038/s41586-024-08435-4.

[15] Roy, M. J.; Winkler, S.; Hughes, S. J.; Whitworth, C.; Galant, M.; Farnaby, W.; Rumpel, K.; Ciulli, A. SPR-Measured Dissociation Kinetics of PROTAC Ternary Complexes Influence Target Degradation Rate. ACS Chem. Biol. 2019, 14 (3), 361 – 368. 10.1021/acschembio.9b00092.

[16] Baek, K.; Krist, D. T.; Prabu, J. R.; Hill, S.; Klügel, M.; Neumaier, L.-M.; von Gronau, S.; Kleiger, G.; Schulman, B. A. NEDD8 Nucleates a Multivalent Cullin–RING– UBE2D Ubiquitin Ligation Assembly. Nature 2020, 578 (7795), 461–466. 10.1038/s41586-020-2000-y.

[17] Crowe, C.; Nakasone, M. A.; Chandler, S.; Craigon, C.; Sathe, G.; Tatham, M. H.; Makukhin, N.; Hay, R. T.; Ciulli, A. Mechanism of Degrader-Targeted Protein Ubiquitinability. Sci. Adv. 2024, 10 (41), eado6492. 10.1126/sciadv.ado6492.

[18] Petzold, G.; Gainza, P.; Annunziato, S.; Lamberto, I.; Trenh, P.; McAllister, L. A.; DeMarco, B.; Schwander, L.; Bunker, R. D.; Zlotosch, M.;, et al. Mining the CRBN Target Space Redefines Rules for Molecular Glue – Induced Neosubstrate Recognition. Science 2025, 389 (6755), eadt6736. 10.1126/science.adt6736.

[19] Békés, M.; Langley, D. R.; Crews, C. M. PROTAC Targeted Protein Degraders: The Past Is Prologue. Nat. Rev. Drug Discovery 2022, 21 (3), 181–200. 10.1038/s41573-021-00371-6.

[20] Gadd, M. S.; Testa, A.; Lucas, X.; Chan, K.-H.; Chen, W.; Lamont, D. J.; Zengerle, M.; Ciulli, A. Structural Basis of PROTAC Cooperative Recognition for Selective Protein Degradation. Nat. Chem. Biol. 2017, 13 (5), 514–521. 10.1038/nchembio.2329.

[21] Nowak, R. P.; DeAngelo, S. L.; Buckley, D.; He, Z.; Donovan, K. A.; An, J.; Safaee, N.; Jedrychowski, M. P.; Ponthier, C. M.; Ishoey, M.;, et al. Plasticity in Binding Confers Selectivity in Ligand-Induced Protein Degradation. Nat. Chem. Biol. 2018, 14 (7), 706 – 714. 10.1038/s41589-018-0055-y.

[22] Watson, E. R.; Novick, S.; Matyskiela, M. E.; Chamberlain, P. P.; de la Peña, A. H.; Zhu, J.; Tran, E.; Griffin, P. R.; Wertz, I. E.; Lander, G. C. Molecular Glue CELMoD Compounds Are Regulators of Cereblon Conformation. Science 2022, 378 (6619), 549 – 553. 10.1126/science.add7574.

[23] Matyskiela, M. E.; Clayton, T.; Zheng, X.; Mayne, C.; Tran, E.; Carpenter, A.; Pagarigan, B.; McDonald, J.; Rolfe, M.; Hamann, L. G.;, et al. Crystal Structure of the SALL4–Pomalidomide– Cereblon – DDB1 Complex. Nat. Struct. Mol. Biol. 2020, 27 (4), 319 – 322. 10.1038/s41594-020-0405-9.

[24] Weiss, D. R.; Bortolato, A.; Sun, Y.; Cai, X.; Lai, C.; Guo, S.; Shi, L.; Shanmugasundaram, V. On Ternary Complex Stability in Protein Degradation: In Silico Molecular Glue Binding Affinity Calculations. J. Chem. Inf. Model. 2023, 63 (8), 2382 – 2392. 10.1021/acs.jcim.2c01386.

[25] Du, J.; Luo, C.; Feng, J.; Sun, X.; Li, Y.; Cheng, J.; Kang, Z. Exposing Hidden Binding Pockets in Cereblon: His378 Conformational Dynamics Inform Novel Ligand Design. J. Phys. Chem. B 2026, 130 (1), 586–597. 10.1021/acs.jpcb.5c07177.

[26] Martín, V.; Andjelkovic, M.; Barrientos, C.; Leon, I.; Tuñón, I. Binding Modes of Thalidomide Derivatives in Cereblon–Neosubstrate Complexes Revealed by Molecular Dynamics and Free Energy Calculations. ACS Omega 2026, 11 (29), 44515 – 44525. 10.1021/acsomega.6c06210.

[27] Tan, B.; Ciulli, A.; Michel, J. Predicting Ternary Complex Stability through Binding Free-Energy Calculations in the Geometric Route. J. Chem. Theory Comput. 2026, 22 (21), 11662– 11675. 10.1021/acs.jctc.6c01541.

[28] Ge, J.; Li, S.; Weng, G.; Wang, H.; Fang, M.; Sun, H.; Deng, Y.; Hsieh, C.-Y.; Li, D.; Hou, T. PROTAC-DB 3.0: An Updated Database of PROTACs with Extended Pharmacokinetic Parameters. Nucleic Acids Res. 2025, 53 (D1), D1510–D1515. 10.1093/nar/gkae768.

[29] Wang, X.; Zhuang, Z.; Zhang, C.; Zhang, B.; Zhan, W.; Wang, Y.; Liu, Z.; Yuan, S.; Niu, W.; He, Q.;, et al. MolGlueDB: An Online Database of Molecular Glues. Nucleic Acids Res. 2026, 54 (D1), D1510–D1518. 10.1093/nar/gkaf811.

[30] Zhu, J.; Liao, Y.; Lin, H.; Xie, J.; Deng, Z.; Han, J.; Zhang, Z.; Xiao, J.; Wang, Z.; Zhang, S.;, et al. MGTbind: A Comprehensive Database of Molecular Glue Ternary Interactome. Nucleic Acids Res. 2026, 54 (D1), D1500–D1509. 10.1093/nar/gkaf1075.

[31] Li, C.; Luo, H.; Pang, Y.; Liu, Y.; Luo, Y.; Liang, X.; Li, H.; Li, W.; Wang, L. MGDB: A Curated Database for Molecular Glues. Nucleic Acids Res. 2026, 54 (D1), D1488 – D1499. 10.1093/nar/gkaf1131.

[32] Rodríguez-Espigares, I.; Torrens-Fontanals, M.; Tiemann, J. K. S.; Aranda-García, D.; Ramírez-Anguita, J. M.; Stepniewski, T. M.; Worp, N.; Varela-Rial, A.; Morales-Pastor, A.; Medel-Lacruz, B.;, et al. GPCRmd Uncovers the Dynamics of the 3D-GPCRome. Nat. Methods 2020, 17 (8), 777–787. 10.1038/s41592-020-0884-y.

[33] Vander Meersche, Y.; Cretin, G.; Gheeraert, A.; Gelly, J.-C.; Galochkina, T. ATLAS: Protein Flexibility Description from Atomistic Molecular Dynamics Simulations. Nucleic Acids Res. 2024, 52 (D1), D384–D392. 10.1093/nar/gkad1084.

[34] Beltrán, D.; Hospital, A.; Gelpí, J. L.; Orozco, M. A New Paradigm for Molecular Dynamics Databases: The COVID-19 Database, the Legacy of a Titanic Community Effort. Nucleic Acids Res. 2024, 52 (D1), D393–D403. 10.1093/nar/gkad991.

[35] Ting, P. Y.; Borikar, S.; Kerrigan, J. R.; Thomsen, N. M.; Aghania, E.; Hinman, A. E.; Reyes, A.; Pizzato, N.; Fodor, B. D.; Wu, F.;, et al. A Molecular Glue Degrader of the WIZ Transcription Factor for Fetal Hemoglobin Induction. Science 2024, 385 (6704), 91 – 99. 10.1126/science.adk6129.

[36] Kerrigan, J. R.; Thomsen, N. M.; Cernijenko, A.; Kochanek, S. E.; Dewhurst, J.; O’Brien, G.; Ware, N. F.; Sanchez, C. C.; Manning, J. R.; Ma, X.;, et al. Discovery and Optimization of First-in-Class Molecular Glue Degraders of the WIZ Transcription Factor for Fetal Hemoglobin Induction to Treat Sickle Cell Disease. J. Med. Chem. 2024, 67 (22), 20682 – 20694. 10.1021/acs.jmedchem.4c02251.

[37] Lin, J.-H.; Perryman, A. L.; Schames, J. R.; McCammon, J. A. Computational Drug Design Accommodating Receptor Flexibility: The Relaxed Complex Scheme. J. Am. Chem. Soc. 2002, 124 (20), 5632–5633. 10.1021/ja0260162.

[38] Amaro, R. E.; Baudry, J.; Chodera, J.; Demir, Ö.; McCammon, J. A.; Miao, Y.; Smith, J. C. Ensemble Docking in Drug Discovery. Biophys. J. 2018, 114 (10), 2271 – 2278. 10.1016/j.bpj.2018.02.038.

[39] Berman, H. M.; Westbrook, J.; Feng, Z.; Gilliland, G.; Bhat, T. N.; Weissig, H.; Shindyalov, I. N.; Bourne, P. E. The Protein Data Bank. Nucleic Acids Res. 2000, 28 (1), 235 – 242. 10.1093/nar/28.1.235.

[40] Shi, Z.; Gao, X.; Xu, M.; Zhu, X.; Wang, P.; Yang, Y.; Yang, Z.; Zhou, R. PRISM: A High-Throughput Simulation Infrastructure for CADD Agents. bioRxiv 2026, 2026.04.02.716083. Preprint. 10.64898/2026.04.02.716083.

[41] Bayly, C. I.; Cieplak, P.; Cornell, W.; Kollman, P. A. A Well-Behaved Electrostatic Potential Based Method Using Charge Restraints for Deriving Atomic Charges: The RESP Model. J. Phys. Chem. 1993, 97 (40), 10269–10280. 10.1021/j100142a004.

[42] Maier, J. A.; Martinez, C.; Kasavajhala, K.; Wickstrom, L.; Hauser, K. E.; Simmerling, C. ff14SB: Improving the Accuracy of Protein Side Chain and Backbone Parameters from ff99SB. J. Chem. Theory Comput. 2015, 11 (8), 3696–3713. 10.1021/acs.jctc.5b00255.

[43] Wang, J.; Wolf, R. M.; Caldwell, J. W.; Kollman, P. A.; Case, D. A. Development and Testing of a General Amber Force Field. J. Comput. Chem. 2004, 25 (9), 1157 – 1174. 10.1002/jcc.20035.

[44] He, X.; Man, V. H.; Yang, W.; Lee, T.-S.; Wang, J. A Fast and High-Quality Charge Model for the Next Generation General AMBER Force Field. J. Chem. Phys. 2020, 153 (11), 114502. 10.1063/5.0019056.

[45] Jorgensen, W. L.; Chandrasekhar, J.; Madura, J. D.; Impey, R. W.; Klein, M. L. Comparison of Simple Potential Functions for Simulating Liquid Water. J. Chem. Phys. 1983, 79 (2), 926– 935. 10.1063/1.445869.

[46] Abraham, M. J.; Murtola, T.; Schulz, R.; Páll, S.; Smith, J. C.; Hess, B.; Lindahl, E. GROMACS: High Performance Molecular Simulations through Multi-Level Parallelism from Laptops to Supercomputers. SoftwareX 2015, 1–2, 19–25. 10.1016/j.softx.2015.06.001.

[47] Páll, S.; Zhmurov, A.; Bauer, P.; Abraham, M.; Lundborg, M.; Gray, A.; Hess, B.; Lindahl, E. Heterogeneous Parallelization and Acceleration of Molecular Dynamics Simulations in GROMACS. J. Chem. Phys. 2020, 153 (13), 134110. 10.1063/5.0018516.

[48] Hess, B.; Bekker, H.; Berendsen, H. J. C.; Fraaije, J. G. E. M. LINCS: A Linear Constraint Solver for Molecular Simulations. J. Comput. Chem. 1997, 18 (12), 1463 – 1472. 10.1002/(SICI)1096-987X(199709)18:12<1463::AID-JCC4>3.0.CO;2-H.

[49] Darden, T.; York, D.; Pedersen, L. Particle Mesh Ewald: An N⋅ log(N) Method for Ewald Sums in Large Systems. J. Chem. Phys. 1993, 98 (12), 10089 – 10092. 10.1063/1.464397.

[50] Bussi, G.; Donadio, D.; Parrinello, M. Canonical Sampling through Velocity Rescaling. J. Chem. Phys. 2007, 126 (1), 014101. 10.1063/1.2408420.

[51] Bernetti, M.; Bussi, G. Pressure Control Using Stochastic Cell Rescaling. J. Chem. Phys. 2020, 153 (11), 114107. 10.1063/5.0020514.

[52] Ichiye, T.; Karplus, M. Collective Motions in Proteins: A Covariance Analysis of Atomic Fluctuations in Molecular Dynamics and Normal Mode Simulations. Proteins 1991, 11 (3), 205–217. 10.1002/prot.340110305.

[53] Lee, B.; Richards, F. M. The Interpretation of Protein Structures: Estimation of Static Accessibility. J. Mol. Biol. 1971, 55 (3), 379 – 400. 10.1016/0022-2836(71)90324-X.

[54] Gainza, P.; Sverrisson, F.; Monti, F.; Rodolà, E.; Boscaini, D.; Bronstein, M. M.; Correia, B. E. Deciphering Interaction Fingerprints from Protein Molecular Surfaces Using Geometric Deep Learning. Nat. Methods 2020, 17 (2), 184–192. 10.1038/s41592-019-0666-6.

[55] Lloyd, S. Least Squares Quantization in PCM. IEEE Trans. Inf. Theory 1982, 28 (2), 129–137. 10.1109/TIT.1982.1056489.

[56] Rousseeuw, P. J. Silhouettes: A Graphical Aid to the Interpretation and Validation of Cluster Analysis. J. Comput. Appl. Math. 1987, 20, 53 – 65. 10.1016/0377-0427(87)90125-7.

[57] Pedregosa, F.; Varoquaux, G.; Gramfort, A.; Michel, V.; Thirion, B.; Grisel, O.; Blondel, M.; Prettenhofer, P.; Weiss, R.; Dubourg, V.;, et al. Scikit-learn: Machine Learning in Python. J. Mach. Learn. Res. 2011, 12 (85), 2825–2830. https://jmlr.org/papers/v12/pedregosa11a.html.

[58] Bondi, A. van der Waals Volumes and Radii. J. Phys. Chem. 1964, 68 (3), 441 – 451. 10.1021/j100785a001.

[59] Kim, S.; Chen, J.; Cheng, T.; Gindulyte, A.; He, J.; He, S.; Li, Q.; Shoemaker, B. A.; Thiessen, P. A.; Yu, B.;, et al. PubChem 2025 Update. Nucleic Acids Res. 2025, 53 (D1), D1516–D1525. 10.1093/nar/gkae1059.

[60] Langousis, G.; Gainza, P.; Hunkeler, M.; Kapsitidou, D.; Donckele, E. J.; Annunziato, S.; Wiedmer, L.; Jones, K. F. M.; DeMarco, B.; Quan, C.;, et al. A Degron-Mimicking Molecular Glue Drives CRBN Homo-Dimerization and Degradation. Nat. Commun. 2025, 16 (1), 10157. 10.1038/s41467-025-65094-3.

[61] Krönke, J.; Fink, E. C.; Hollenbach, P. W.; MacBeth, K. J.; Hurst, S. N.; Udeshi, N. D.; Chamberlain, P. P.; Mani, D. R.; Man, H. W.; Gandhi, A. K.;, et al. Lenalidomide Induces Ubiquitination and Degradation of CK1α in del(5q) MDS. Nature 2015, 523 (7559), 183–188. 10.1038/nature14610.

