## Supplemental Tables and Figures, and will be used for the link to the file on the preprint site. for "CRBN MD Database: A Standardized Atlas of Receptor–Neosurface Organization in Molecular-Glue Ternary Complexes"

* Correspondence: zx.yang@zju.edu.cn (Z.Y.)

### ***Supporting Figures, Methods, and Tables***

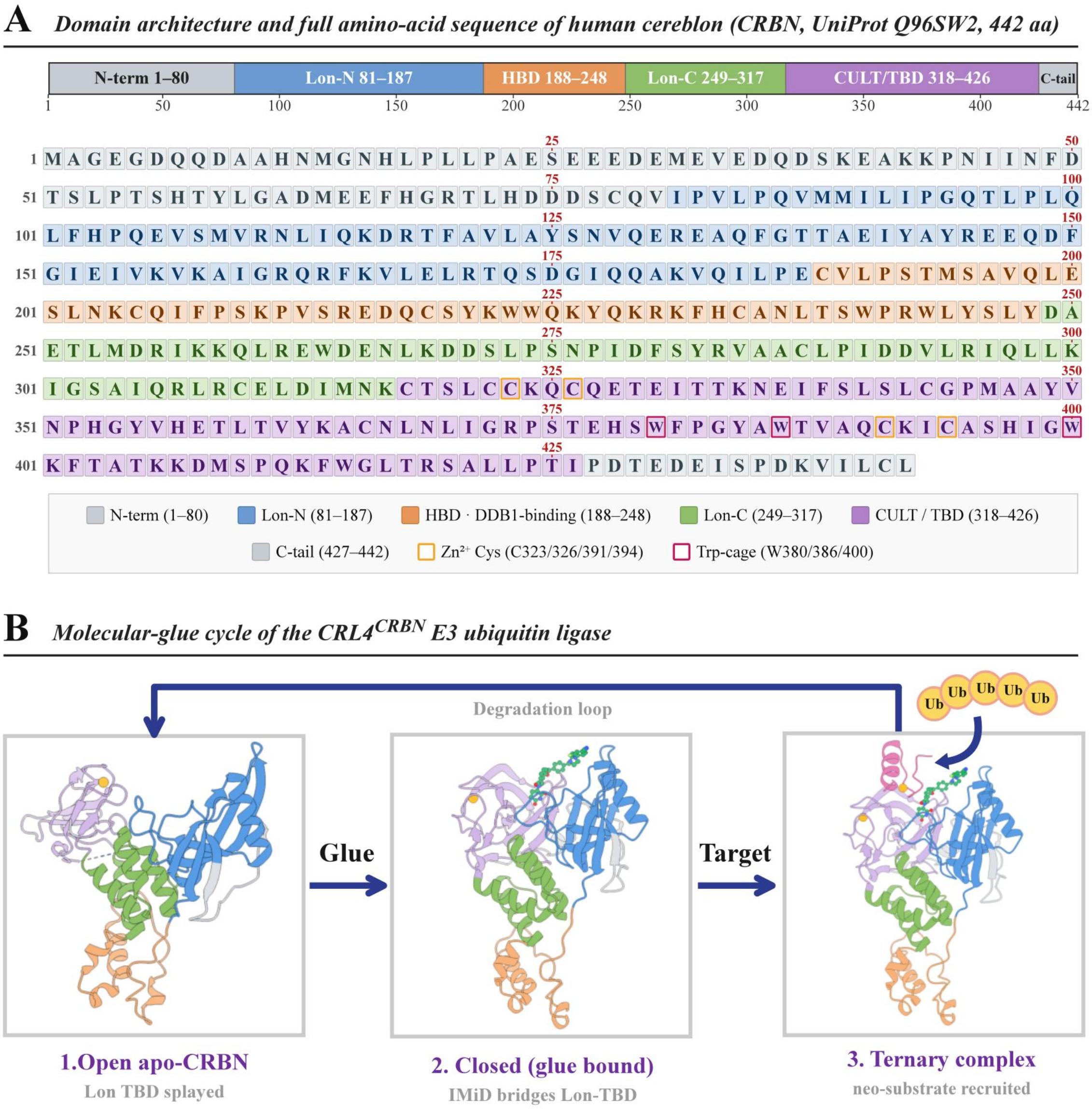



**Figure S1. Domain architecture of human CRBN and schematic of molecular-glue-mediated degradation. (A)** Domain organization and amino acid sequence of human CRBN (UniProt Q96SW2; 442 residues). The N-terminal region, Lon-N, DDB1-binding helical bundle domain (HBD), Lon-C, CULT/thalidomide-binding domain (TBD), and C-terminal tail are indicated; zinc-coordinating cysteines and the tri-tryptophan cage are highlighted. **(B)** Illustrative sequence of open apo CRBN (1), a closed glue-bound state (2), and a neosubstrate-bound ternary complex (3), followed by substrate polyubiquitination and proteasomal degradation. Other components of the $CRL4^{CRBN}$ ubiquitin ligase are omitted for clarity.

#### **Method S1.** Conformational fluctuations of substituents and steric availability in CRBN–WIZ ternary complexes

Three independent 500 ns trajectories were available for each of dWIZ-1 (8TZX), WIZ-5 (9DJT), and WIZ-6 (9DJX). Starting at 0 ns, we extracted one frame every 0.5 ns, yielding 1,001 frames per trajectory. In addition to the root-mean-square fluctuation (RMSF) described in **Section 2.7** of the main text, we calculated fluctuations in the distances between side-chain atoms and the core. For each side-chain atom shown in **Figure 4A**, we calculated the variance in its distance to each of the nine heavy atoms of the fused ring system over a single trajectory and then took the square root of the arithmetic mean of the nine variances. This quantity depends only on intramolecular distances and requires no trajectory alignment.

To compare the positions of the terminal methyl group, we superposed all frames from the three trajectories of each system onto a common reference structure using the nine heavy atoms of the fused isoindolinone ring system. For each frame of the first trajectory, we counted the observations within a sphere of radius 1.5 Å centered on the position of the terminal methyl carbon in that frame. We designated the center with the highest count as $M$, choosing the earliest occurrence in the event of a tie. For dWIZ-1, WIZ-5, and WIZ-6, $M$ was taken from the conformations at 238.5, 466.5, and 65.0 ns, respectively. The same $M$ was used for all three trajectories of a given system. To examine a one-carbon extension, we placed a virtual carbon atom according to the orientation of the *N*-ethyl group in each frame, fixing the new C–C bond length at 1.53 Å, the C–C–C bond angle at 112°, and the N–C–C–C dihedral angle at 180°. We evaluated both $M$ and the extension site using the carbon probe criterion described in **Section 2.7** of the main text.

**Table S1.** Results of stepwise screening to construct the WIZ analog library from the PubChem cyclic imide subset.

| Screening step | Retention criterion or procedure | Removed | Retained |
| --- | --- | ---: | ---: |
| Initial subset | PubChem records related to cyclic imides | — | 805,528 |
| Elemental prescreen[a] | N occurs at least twice and O at least four times in the SMILES string | 265,175 | 540,353 |
| Substructure search | Match to the common core and a divalent oxygen at the specified position on the aromatic ring | 532,558 | 7,795 |
| Connectivity and match location[b] | Oxygen bonded to a second carbon atom, a single distinct matching component, and a unique core match | 119 | 7,676 |
| Anchor configuration[c] | Glutarimide stereocenter with the same configuration as in the parent compound | 7,121 | 555 |
| Stereochemical completeness | Configurations specified for all other potential stereogenic units | 72 | 483 |
| Structure deduplication | Merge records with identical canonical isomeric SMILES | 9 | 474 |
| Candidate analogs | List the three known molecular glues separately as controls | 3 | 471 |

[a] The prescreen used case-insensitive character counts. Counts refer to original records before deduplication and to distinct structures thereafter.

[b] Structurally identical matching components within a record were counted as one. Of the 119 records excluded, 36 failed the requirement that the oxygen be bonded to a second carbon atom, 73 contained two or more structurally distinct matching components, and 10 had multiple core matches within the same component.

[c] The configuration of this stereocenter was unspecified in 6,927 records and opposite to that of the parent compound in a further 194.

### **Method S2.** Search for WIZ molecular-glue analogs and calculation of geometric coverage

Starting with a PubChem[S29] subset of 805,528 records related to cyclic imides, we used RDKit 2026.03.1[S30] to search for the glutarimide–isoindolinone core common to the three WIZ molecular glues and an oxygen atom at the specified position on the aromatic ring. The SMARTS expression used for the search is shown below.

```
[O;D2]-[c]1[c][c][c]2[c]([c]1)[CH2][N]([C@H]1[CH2][CH2]C(=O)[NH]C1=O)C2=O
```

We ignored chirality in the initial matching step. We then required the oxygen at the specified position to be bonded to a second carbon atom, forming an Ar–O–C linkage. This criterion allowed the linking oxygen to form part of a ring or to be bonded to a carbonyl carbon and permitted substituents at other positions on the aromatic ring. After identifying a unique core match as described in **Table S1**, we enabled chiral matching and required the configuration of the glutarimide stereocenter to match that specified by [C@H] in the query. We extracted the component containing the core, identified potential stereogenic units using RDKit’s FindPotentialStereo, and retained only structures for which all configurations were specified in the original record. We preserved formal charges and stereochemical information and removed duplicates on the basis of canonical isomeric SMILES.

We used the same conformational sampling procedure for the 471 analogs and the 3 known molecular glues. After adding hydrogen atoms, we generated two conformer sets of up to 24 conformers each using ETKDGv3[S31] with random seeds of 310129 and 670033, respectively, applying an RMSD threshold of 0.35 Å to remove redundant conformers. We optimized the conformers for up to 600 steps using the MMFF94 force field[S32] and retained only converged conformers within 8 kcal $mol^{-1}$ of the lowest energy in each set.

We superposed the nine heavy atoms of the fused ring system and the oxygen atom at the specified substitution site in each candidate conformer onto the corresponding atoms in each of the three parent reference structures. For each system, we retained only conformers with a fitting RMSD of no more than 0.50 Å. After aligning each frame on the nine heavy atoms of the fused ring system, we translated each candidate conformer without changing its fitted orientation so that its linking oxygen coincided with the aryl ether oxygen of the parent ligand in that frame.

We extracted one frame every 2.5 ns, yielding 201 frames per trajectory. For each substituent heavy atom outside the common substructure, we calculated its van der Waals overlap with protein heavy atoms, the structural zinc ion, and core heavy atoms at least four covalent bonds away from the substituent atom, subtracting the interatomic distance from the sum of the two atomic radii. The radii of C, N, O, S, Zn, F, Cl, and Br were 1.70, 1.55, 1.52, 1.80, 1.39, 1.47, 1.75, and 1.85 Å, respectively.[S33] A frame qualified only if, in the same pose, the maximum overlap did not exceed 0.40 Å and at least one substituent heavy atom lay within 4.5 Å of a WIZ heavy atom.

For each conformer set in each system, we selected up to three poses sequentially in trajectory 1, choosing at each step the pose that covered the most additional qualifying frames. Ties were resolved by favoring the pose that covered more frames in total and then the pose with the lower energy. If no pose covered any additional frames, we selected the remaining poses by total frame coverage. We applied the selected poses to trajectories 2 and 3, counting each frame at most once.

Let $n_{\mathrm{sr}}$ denote the total number of qualifying frames across the three systems for conformer set $s$ and evaluation trajectory $r$. Because all systems had the same number of frames, dividing $n_{\mathrm{sr}}$ by 603 gives the equally weighted mean geometric coverage across the three systems. We ranked the analogs by the lowest of the four means ($C_{\mathrm{min}}$) to reduce the influence of any single sampling condition on the ranking.

$$C_{\mathrm{min}} = \frac{\mathrm{min}(n_{12},n_{13},n_{22},n_{23})}{603} \tag{S1}$$

**Table S2.** Inventory of molecular-glue systems in the CRBN MD Database.

| Molecular glue | Structure | SMILES | Molecular formula | Target | PDB ID | Ref |
|---|---|---|---|---|---|---|
| (S)-5-OH-Thalidomide | 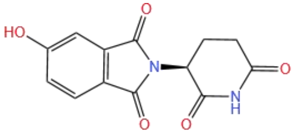 | O=C1N(C(=O)C=2C1=CC(O)=CC2)[C@@H]3C(=O)NC(=O)CC3 | $C_{13}H_{10}N_2O_5$ | SALL4 | 7BQV | [S1] |
| (S)-Thalidomide | 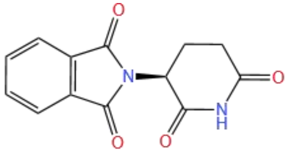 | O=C1N(C(=O)C=2C1=CC=CC2)[C@@H]3C(=O)NC(=O)CC3 | $C_{13}H_{10}N_2O_4$ | SALL4;<br>IKZF3 | 7BQU;<br>9UUQ | [S1]<br>[S2] |
| ALV1 | 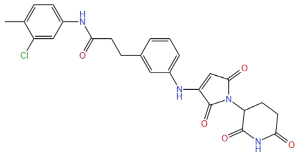 | O=C1C=C(NC2=CC=CC(=C2)CCC(=O)NC3=CC=C(C(Cl)=C3)C)C(=O)N1C4C(=O)NC(=O)CC4 | $C_{25}H_{23}ClN_4O_5$ | IKZF2 | 7LPS;<br>9E2U | [S3]<br>[S4] |
| ALV2 | 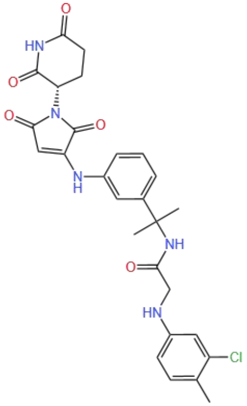 | Cc1ccc(NCC(=O)NC(C)(C)c2cccc(NC3=CC(=O)N([C@H]4CCC(=O)NC4=O)C3=O)c2)cc1Cl | $C_{27}H_{28}ClN_5O_5$ | IKZF2 | 9SQ6 | [S5] |

| Molecular glue | Structure | SMILES | Molecular formula | Target | PDB ID | Ref |
| --- | --- | --- | --- | --- | --- | --- |
| CC-885 | 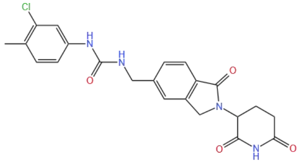  | O=C1N(CC=2C1=CC=C(CNC(NC3=CC(Cl)=C(C)C=C3)=O)C2)C4C(=O)NC(=O)CC4 | $C_{22}H_{21}ClN_4O_4$ | GSPT1; IKZF1 | 5HXB; 9Q2D | [S6] [S7] |
| CC-90009 | 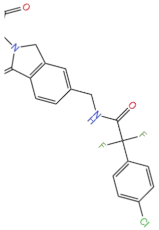  | O=C1N(CC=2C1=CC=C(CNC(C(F)(F)C3=CC=C(Cl)C=C3)=O)C2)C4C(=O)NC(=O)CC4 | $C_{22}H_{18}ClF_2N_3O_4$ | GSPT1 | 6XK9 | [S8] |
| Compound-1 (A1IWG) | 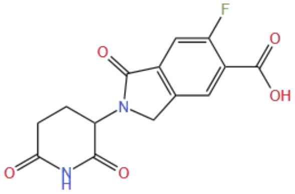  | OC(=O)c1cc2CN(C3CCC(=O)NC3=O)C(=O)c2cc1F | $C_{14}H_{11}FN_2O_5$ | GSPT1 | 9HNE | [S9] |

| Molecular glue | Structure | SMILES | Molecular formula | Target | PDB ID | Ref |
| --- | --- | --- | --- | --- | --- | --- |
| DKY709 | 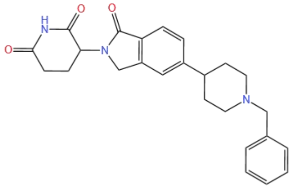  | O=C1C=2C(CN1C3C(=O)NC(=O)CC3)=CC(=CC2)C4CCN(CC5=CC=CC=C5)CC4 | $C_{25}H_{27}N_3O_3$ | IKZF2 | 7U8F;<br>8DEY | [S10]<br>[S10] |
| FPFT-2216 | 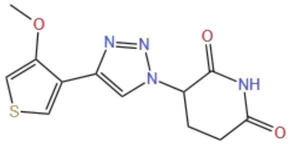  | COc1cscc1c1nnn(c1)C1CCC(=O)NC1=O | $C_{12}H_{12}N_4O_3S$ | PPIL4;<br>PDE6D;<br>mTOR | 9DWV;<br>9DWW;<br>9NGT | [S11]<br>[S11]<br>[S12] |
| I-19<br>(A1CNP) | 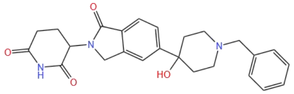  | O=C1NC(=O)CCC1N1Cc2cc(ccc2C1=O)C1(O)CCN(Cc2ccccc2)CC1 | $C_{25}H_{27}N_3O_4$ | IKZF2 | 9Q22 | [S7] |

| Molecular glue | Structure | SMILES | Molecular formula | Target | PDB ID | Ref |
| --- | --- | --- | --- | --- | --- | --- |
| Iberdomide | 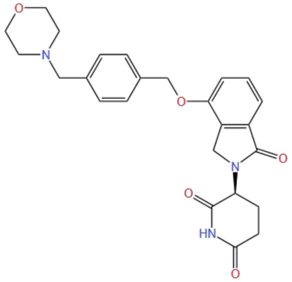  | O(CC1=CC=C(CN2CCOCC2)C=C1)C3=C4C(C(=O)N(C4)[C@@H]5C(=O)NC(=O)CC5)=CC=C3 | $C_{25}H_{27}N_3O_5$ | IKZF1;<br>SALL4;<br>IKZF3 | 8D80;<br>8U15;<br>9V0C | [S13]<br>[S14]<br>[S2] |
| Lenalidomide | 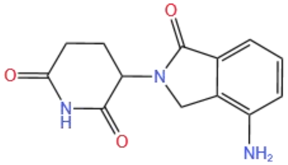  | NC1=C2CN(C3CCC(=O)NC3=O)C(=O)C2=CC=C1 | $C_{13}H_{13}N_3O_3$ | CK1α;<br>IKZF3 | 5FQD;<br>9V09 | [S15]<br>[S2] |
| MRT-23227 | 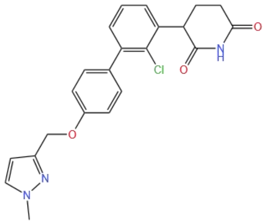  | O=C1NC(=O)C(C=2C=CC=C(C=3C=CC(OCC4=NN(C=C4)C)=CC3)C2Cl)CC1 | $C_{22}H_{20}ClN_3O_3$ | VAV1 | 9NFR | [S12] |
| MRT-31619 | 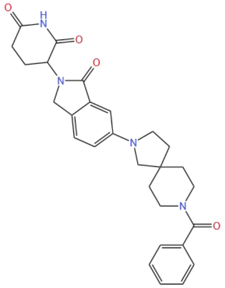  | O=C(N1CCC2(CN(C3=CC=C(CN(C4C(NC(CC4)=O)=O)C5=O)C5=C3)CC2)CC1)C6=CC=CC=C6 | $C_{28}H_{30}N_4O_4$ | CRBN | 9HPI;<br>9HPJ | [S16]<br>[S16] |

| Molecular glue | Structure | SMILES | Molecular formula | Target | PDB ID | Ref |
| --- | --- | --- | --- | --- | --- | --- |
| MRT-3486 | 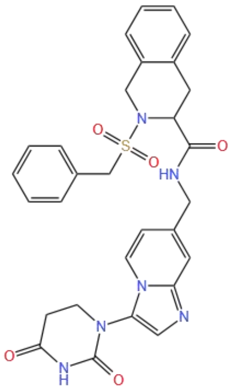  | O=C1NC(=O)CCN1c1cnc2cc(ccn12)CNC(=O)C1Cc2ccccc2CN1S(=O)(=O)Cc1ccccc1 | $C_{29}H_{28}N_6O_5S$ | NEK7 | 9NFQ | [S12] |
| MRT-5702 | 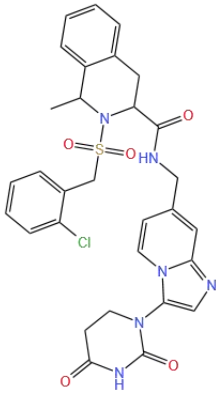  | O=C1NC(=O)CCN1c1cnc2cc(ccn12)CNC(=O)C1Cc2ccccc2C(C)N1S(=O)(=O)Cc1ccccc1Cl | $C_{30}H_{29}ClN_6O_5S$ | G3BP2 | 9OS2 | [S17] |

| Molecular glue | Structure | SMILES | Molecular formula | Target | PDB ID | Ref |
| --- | --- | --- | --- | --- | --- | --- |
| Mezigdomide | 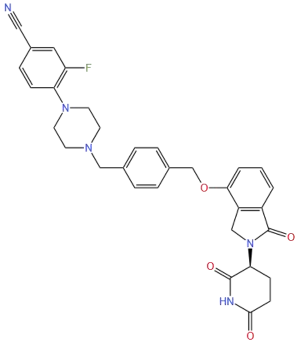  | O(CC1=CC=C(CN2CCN(CC2)C3=C(F)C=C(C#N)C=C3)C=C1)C4=C5C(C(=O)N(C5)[C@@H]6C(=O)NC(=O)CC6)=CC=C4 | $C_{32}H_{30}FN_5O_4$ | IKZF1;<br>SALL4;<br>IKZF3 | 8D7Z;<br>8RQC;<br>9NWS;<br>9NWT;<br>9UUM | [S13]<br>[S18]<br>[S4]<br>[S4]<br>[S2] |
| Pomalidomide | 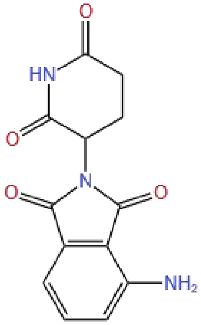  | Nc1cccc2C(=O)N(C3CCC(=O)NC3=O)C(=O)c12 | $C_{13}H_{11}N_3O_4$ | IKZF1;<br>SALL4;<br>ZNF692;<br>IKZF3 | 6H0F;<br>6H0G;<br>6UML;<br>8U16;<br>8U17;<br>9SQ4;<br>9SQ5;<br>9V0A | [S19]<br>[S19]<br>[S20]<br>[S14]<br>[S14]<br>[S5]<br>[S5]<br>[S2] |

| Molecular glue | Structure | SMILES | Molecular formula | Target | PDB ID | Ref |
|---|---|---|---|---|---|---|
| dHuR-2 | 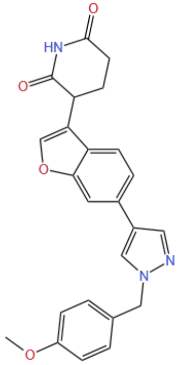  | COc1ccc(Cn2cc(cn2)c3ccc4c(occ4C5CCC(=O)NC5=O)c3)cc1 | $C_{24}H_{21}N_3O_4$ | HuR | 9W2F | [S21] |
| B11 (A1E59) | 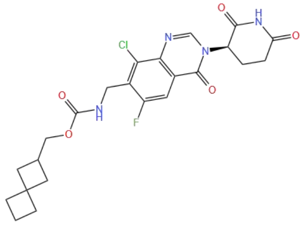  | Fc1cc2C(=O)N(C=Nc2c(Cl)c1CNC(=O)OCC3CC4(CCC4)C3)[C@@H]5CCC(=O)NC5=O | $C_{23}H_{24}ClFN_4O_5$ | CDK2 | 23SR | [S22] |
| Cemsidomide | 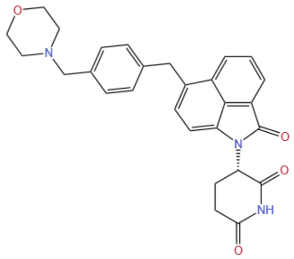  | O=C1CC[C@H](N2C(=O)c3cccc4c(Cc5ccc(CN6CCOCC6)cc5)ccc2c34)C(=O)N1 | $C_{28}H_{27}N_3O_4$ | IKZF3 | 9V0F | [S2] |

| Molecular glue | Structure | SMILES | Molecular formula | Target | PDB ID | Ref |
| --- | --- | --- | --- | --- | --- | --- |
| Compound 4 (A1C5C) | 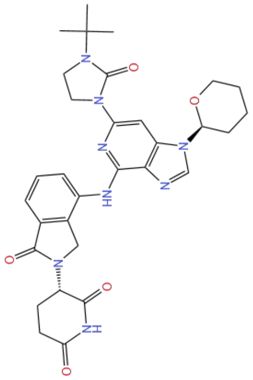 | CC(C)(C)N1CCN(C1=O)c2cc3n(cnc3c(Nc4cccc5C(=O)N(Cc45)[C@H]6CCC(=O)NC6=O)n2)[C@@H]7CCCCO7 | $C_{31}H_{36}N_8O_5$ | KAT2A | 10DW | [S23] |
| dWIZ-1 | 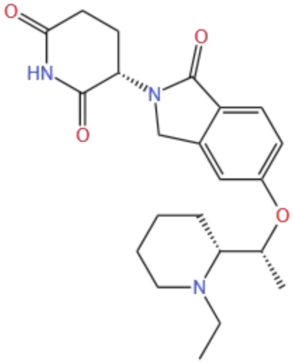 | CCN1CCCC[C@@H]1[C@@H](C)Oc2ccc3C(=O)N(Cc3c2)[C@H]4CCC(=O)NC4=O | $C_{22}H_{29}N_3O_4$ | WIZ | 8TZX | [S24] |

| Molecular glue | Structure | SMILES | Molecular formula | Target | PDB ID | Ref |
| --- | --- | --- | --- | --- | --- | --- |
| GT19630 | 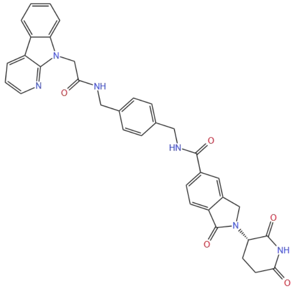  | O=C1CC[C@H](N2Cc3cc(ccc3C2=O)C(=O)NCc4ccc(CNC(=O)Cn5c6ccccc6c7cccnc57)cc4)C(=O)N1 | $C_{35}H_{30}N_6O_5$ | GSPT1 | 12BP | [S25] |
| TNG-4857 | 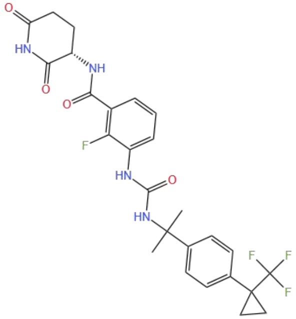  | CC(C)(NC(=O)Nc1cccc(C(=O)N[C@H]2CCC(=O)NC2=O)c1F)c3ccc(cc3)C4(CC4)C(F)(F)F | $C_{26}H_{26}F_4N_4O_4$ | HBS1L | 11MR | [S26] |
| TNG961 | 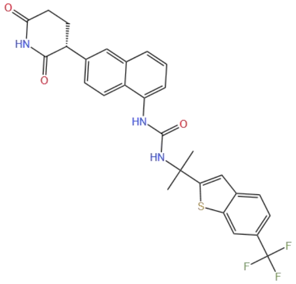  | CC(C)(NC(=O)Nc1cccc2cc(ccc12)[C@H]3CCC(=O)NC3=O)c4sc5cc(ccc5c4)C(F)(F)F | $C_{28}H_{24}F_3N_3O_3S$ | HBS1L | 10AY | [S26] |

| Molecular glue | Structure | SMILES | Molecular formula | Target | PDB ID | Ref |
| --- | --- | --- | --- | --- | --- | --- |
| TRI-611 | 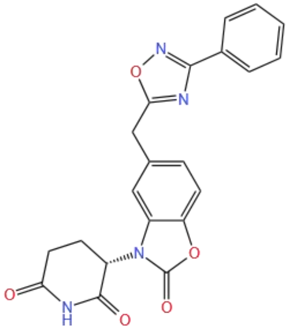  | O=C1CC[C@H](N2C(=O)Oc3ccc(Cc4onc(n4)c5ccccc5)cc23)C(=O)N1 | $C_{21}H_{16}N_4O_5$ | ALK | 9XZG | [S27] |
| WIZ-5 | 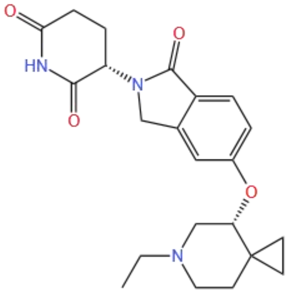  | CCN1CCC2(CC2)[C@H](C1)Oc3ccc4C(=O)N(Cc4c3)[C@H]5CCC(=O)NC5=O | $C_{22}H_{27}N_3O_4$ | WIZ | 9DJT | [S28] |

| Molecular glue | Structure | SMILES | Molecular formula | Target | PDB ID | Ref |
|---|---|---|---|---|---|---|
| WIZ-6 | 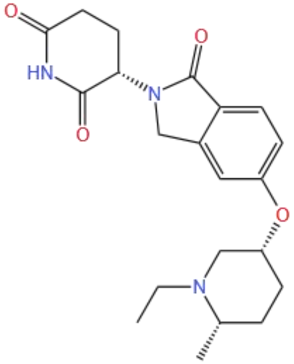 | CCN1C[C@@H](CC[C@@H]1C)Oc2ccc3C(=O)N(Cc3c2)[C@H]4CCC(=O)NC4=O | $C_{21}H_{27}N_3O_4$ | WIZ | 9DJX | [S28] |

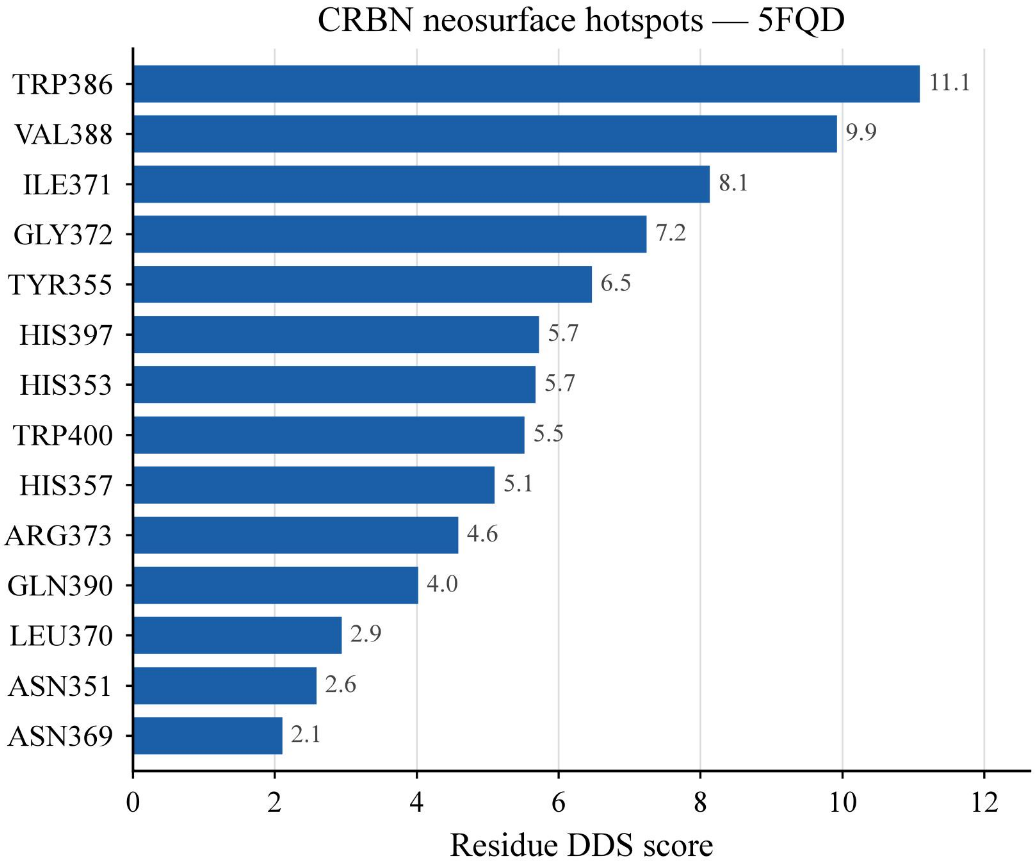


**Figure S2. Residue-level neosurface complementarity in the lenalidomide–CK1α complex (PDB 5FQD).** The 14 highest-scoring CRBN residues are ranked by MaSIF-derived descriptor distance score (DDS). Each bar represents the summed DDS of the surface points assigned to a residue; values are shown at the bar ends. Scores were computed on the experimental starting structure rather than on MD trajectories.

**Table S3.** Root-mean-square fluctuations of five corresponding atoms in the three WIZ molecular glues and fluctuations in their distances to the core.[a]

| | RMSF (Å) | | | Intramolecular distance fluctuation (Å) | | |
|---|---|---|---|---|---|---|
| Side-chain atom | dWIZ-1 | WIZ-5 | WIZ-6 | dWIZ-1 | WIZ-5 | WIZ-6 |
| Aryl ether oxygen | 0.20 | 0.19 | 0.18 | 0.057 | 0.055 | 0.054 |
| Side-chain carbon bonded to the ether oxygen | 0.72 | 0.59 | 0.44 | 0.172 | 0.136 | 0.094 |
| Cyclic amine nitrogen | 1.92 | 1.88 | 1.22 | 0.461 | 0.416 | 0.295 |
| Methylene carbon of the *N*-ethyl group | 2.63 | 2.84 | 1.76 | 0.645 | 0.689 | 0.451 |
| Terminal methyl carbon of the *N*-ethyl group | 3.48 | 3.67 | 2.36 | 0.959 | 1.198 | 0.784 |

[a] Both quantities were calculated independently for each trajectory, and the table reports the arithmetic means across the three trajectories.

**Table S4.** Observed occupancy by the terminal methyl group and steric availability at $M$ and at the one-carbon extension site.[a]

| | Steric availability at $M$ (%) | | | | Observed occupancy by the methyl group (%) | | | | Steric availability at the extension site (%)[b] | | | |
|---|---|---|---|---|---|---|---|---|---|---|---|---|
| Molecular glue | 1 | 2 | 3 | Mean | 1 | 2 | 3 | Mean | 1 | 2 | 3 | Mean |
| dWIZ-1 | 85.3 | 69.7 | 57.0 | 70.7 | 41.4 | 15.6 | 0.0 | 19.0 | 61.3 | 58.1 | 51.7 | 57.1 |
| WIZ-5 | 81.0 | 57.5 | 81.3 | 73.3 | 56.2 | 25.1 | 47.4 | 42.9 | 85.0 | 92.5 | 85.5 | 87.7 |
| WIZ-6 | 92.6 | 94.9 | 96.4 | 94.6 | 55.7 | 8.3 | 52.4 | 38.8 | 84.9 | 59.4 | 86.7 | 77.0 |

[a] The numbers 1, 2, and 3 denote the three independent trajectories. Each percentage was calculated over all 1,001 frames of the corresponding trajectory, and the reported means are arithmetic means of the corresponding percentages across the three trajectories.

[b] When the extension site was blocked, the residue containing the atom with the largest overlap with the carbon probe was designated the occluding residue. The occlusion frequency of each residue was calculated using all 3,003 frames from the three trajectories of the corresponding system as the denominator. For dWIZ-1, the occlusion frequencies of WIZ L869, CRBN H353, and WIZ C878 were 8.8%, 7.9%, and 7.1%, respectively. For WIZ-5, CRBN S375 and R373 each accounted for 3.4% of frames. For WIZ-6, the frequencies were 6.9% for CRBN R373 and 5.5% for WIZ L869.

**Supplementary Data S1** (Data_S1_WIZ.csv) lists the PubChem CID, isomeric SMILES, InChIKey, qualifying frame counts for the four combinations, minimum geometric coverage, and source CIDs before deduplication for all 474 structures.

**Table S5.** Qualifying frame counts and minimum geometric coverage for the three known WIZ molecular glues and the 14 highest-ranked analogs.[a]

| Control or rank | PubChem CID | $n_{12}$ | $n_{13}$ | $n_{22}$ | $n_{23}$ | $C_{\text{min}}$ (%) |
| --- | --- | --- | --- | --- | --- | --- |
| dWIZ-1 | 171715938 | 440 | 420 | 451 | 454 | 69.7 |
| WIZ-5 | 166591926 | 512 | 520 | 417 | 443 | 69.2 |
| WIZ-6 | 166591898 | 500 | 485 | 519 | 530 | 80.4 |
| 1 | 163393678 | 580 | 581 | 578 | 579 | 95.9 |
| 2 | 178527334 | 569 | 589 | 576 | 586 | 94.4 |
| 3 | 155031600 | 556 | 550 | 554 | 557 | 91.2 |
| 4 | 163393716 | 585 | 586 | 548 | 574 | 90.9 |
| 5 | 166591923 | 538 | 545 | 561 | 557 | 89.2 |
| 6 | 134579405 | 580 | 585 | 536 | 564 | 88.9 |
| 7 | 176392349 | 535 | 544 | 546 | 551 | 88.7 |
| 8 | 134579616 | 530 | 557 | 547 | 563 | 87.9 |
| 8 | 176797603 | 530 | 539 | 538 | 553 | 87.9 |
| 10 | 167342134 | 525 | 531 | 527 | 530 | 87.1 |
| 11 | 170708056 | 538 | 550 | 542 | 523 | 86.7 |
| 12 | 178169099 | 566 | 557 | 519 | 540 | 86.1 |
| 13 | 167462730 | 523 | 532 | 522 | 518 | 85.9 |
| 14 | 174210307 | 544 | 553 | 517 | 561 | 85.7 |

[a] The first subscript identifies the conformer set and the second identifies the trajectory. Analogs are ranked in descending order of unrounded $C_{\text{min}}$, with equal scores assigned the same rank. The three controls are excluded from the ranking. For CID 163393678, for example, the smallest number of qualifying frames across the four combinations is 578, giving a $C_{\text{min}}$ of 95.9%.

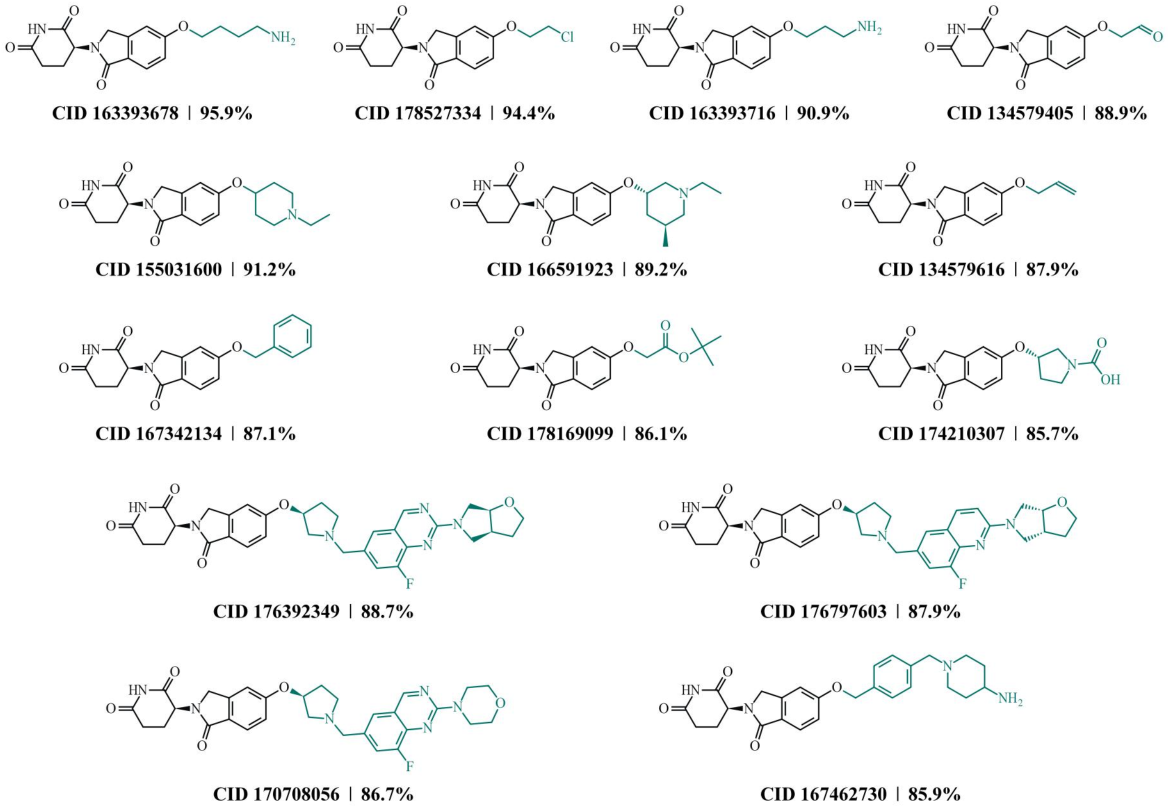


**Figure S3. The 14 WIZ molecular-glue analogs with the highest minimum geometric coverage.** The common core and aryl ether oxygen are shown in black and the variable substituents in teal. The PubChem CID and minimum geometric coverage are shown below each structure. Molecules are grouped into rows by the length of their structures and arranged in descending order of score within each row. **Table S5** gives the overall ranks and the number of qualifying frames for each combination.

### References


[S1] Furihata, H.; Yamanaka, S.; Honda, T.; Miyauchi, Y.; Asano, A.; Shibata, N.; Tanokura, M.; Sawasaki, T.; Miyakawa, T. Structural Bases of IMiD Selectivity That Emerges by 5-Hydroxythalidomide. *Nat. Commun.* **2020**, *11* (1), 4578. https://doi.org/10.1038/s41467-020-18488-4.

[S2] Deng, Z.; Ai, H.; Shi, Q.; Liang, J.; He, Z.; Zheng, J.; Li, H.; Zhang, L.; He, W.; Tao, S.; et al. A Cryptic Interfacial Pocket Uncovered in Full $CRL4^{CRBN}$–IKZF3 Ubiquitylation Complex Enhances IMiD Efficacy. *bioRxiv* **2025**, 2025.06.08.658527. Preprint. https://doi.org/10.1101/2025.06.08.658527.

[S3] Wang, E. S.; Verano, A. L.; Nowak, R. P.; Yuan, J. C.; Donovan, K. A.; Eleuteri, N. A.; Yue, H.; Ngo, K. H.; Lizotte, P. H.; Gokhale, P. C.; et al. Acute Pharmacological Degradation of Helios Destabilizes Regulatory T Cells. *Nat. Chem. Biol.* **2021**, *17* (6), 711–717. https://doi.org/10.1038/s41589-021-00802-w.

[S4] Słabicki, M.; Park, J.; Nowak, R. P.; Roy Burman, S. S.; Pellman, J.; Zou, C.; Razumkov, H.; Carreiro, J.; Rastogi, S.; Goldstein, A.; et al. Expanding the Druggable Zinc-Finger Proteome Defines Properties of Drug-Induced Degradation. *Mol. Cell* **2025**, *85* (16), 3184–3201.e14. https://doi.org/10.1016/j.molcel.2025.07.019.

[S5] Galli, P.; Xiao, S.; Meng, Y.; Hanzl, A.; Bendel, A. M.; Baur, R.; Aguirre, J. D.; Diaz-Rovira, A. M.; Stammnitz, M. R.; Kempf, G.; et al. Proteome-Wide Identification of the Druggable CRBN Interactome. *Nat. Biotechnol.* **2026**. Published online August 13, 2026. https://doi.org/10.1038/s41587-026-03237-7.

[S6] Matyskiela, M. E.; Lu, G.; Ito, T.; Pagarigan, B.; Lu, C.-C.; Miller, K.; Fang, W.; Wang, N.-Y.; Nguyen, D.; Houston, J.; et al. A Novel Cereblon Modulator Recruits GSPT1 to the CRL4CRBN Ubiquitin Ligase. *Nature* **2016**, *535* (7611), 252–257. https://doi.org/10.1038/nature18611.

[S7] Luchini, G.; Liu, S.; Powers, H. L.; Cherney, E.; Zhu, J.; Danga, K.; Thompson, J. W.; Shi, L.; Pagarigan, B.; Wei, D. D.; et al. Application of Weighted Interaction-Fingerprints for Rationalizing Neosubstrate Potency and Selectivity of Cereblon-Based Molecular Glues. *J. Med. Chem.* **2025**, *68* (19), 20657–20674. https://doi.org/10.1021/acs.jmedchem.5c01919.

[S8] Surka, C.; Jin, L.; Mbong, N.; Lu, C.-C.; Jang, I. S.; Rychak, E.; Mendy, D.; Clayton, T.; Tindall, E.; Hsu, C.; et al. CC-90009, a Novel Cereblon E3 Ligase Modulator, Targets Acute Myeloid Leukemia Blasts and Leukemia Stem Cells. *Blood* **2021**, *137* (5), 661–677. https://doi.org/10.1182/blood.2020008676.

[S9] Glaza, P.; Pluta, R.; Odrzywół, K. E.; Klejnot, M.; Wieczorek, M.; Cottens, S.; Coppen, D.; Dobrzański, P.; Drmota, T.; Lis-Grześniak, J.; et al. Targeted Degradation of GSPT1 and NEK7 by a Molecular Glue Prodrug for Treatment of HCC. *Commun. Chem.* **2025**, *8* (1), 247. https://doi.org/10.1038/s42004-025-

01641-9.

[S10] Bonazzi, S.; d’Hennezel, E.; Beckwith, R. E. J.; Xu, L.; Fazal, A.; Magracheva, A.; Ramesh, R.; Cernijenko, A.; Antonakos, B.; Bhang, H.-e. C.; et al. Discovery and Characterization of a Selective IKZF2 Glue Degrader for Cancer Immunotherapy. *Cell Chem. Biol.* **2023**, *30* (3), 235–247.e12. https://doi.org/10.1016/j.chembiol.2023.02.005.

[S11] Baek, K.; Metivier, R. J.; Roy Burman, S. S.; Bushman, J. W.; Yoon, H.; Lumpkin, R. J.; Ryan, J. K.; Abeja, D. M.; Lakshminarayan, M.; Yue, H.; et al. Unveiling the Hidden Interactome of CRBN Molecular Glues. *Nat. Commun.* **2025**, *16* (1), 6831. https://doi.org/10.1038/s41467-025-62099-w.

[S12] Petzold, G.; Gainza, P.; Annunziato, S.; Lamberto, I.; Trenh, P.; McAllister, L. A.; DeMarco, B.; Schwander, L.; Bunker, R. D.; Zlotosch, M.; et al. Mining the CRBN Target Space Redefines Rules for Molecular Glue–Induced Neosubstrate Recognition. *Science* **2025**, *389* (6755), eadt6736. https://doi.org/10.1126/science.adt6736.

[S13] Watson, E. R.; Novick, S.; Matyskiela, M. E.; Chamberlain, P. P.; de la Peña, A. H.; Zhu, J.; Tran, E.; Griffin, P. R.; Wertz, I. E.; Lander, G. C. Molecular Glue CELMoD Compounds Are Regulators of Cereblon Conformation. *Science* **2022**, *378* (6619), 549–553. https://doi.org/10.1126/science.add7574.

[S14] Ma, X.; Leon, B.; Ornelas, E.; Dovala, D.; Tandeske, L.; Luu, C.; Pardee, G.; Widger, S.; Solomon, J. M.; Beckwith, R. E. J.; et al. Structural and Biophysical Comparisons of the Pomalidomide- and CC-220-Induced Interactions of SALL4 with Cereblon. *Sci. Rep.* **2023**, *13* (1), 22088. https://doi.org/10.1038/s41598-023-48606-3.

[S15] Petzold, G.; Fischer, E. S.; Thomä, N. H. Structural Basis of Lenalidomide-Induced CK1α Degradation by the CRL4CRBN Ubiquitin Ligase. *Nature* **2016**, *532* (7597), 127–130. https://doi.org/10.1038/nature16979.

[S16] Langousis, G.; Gainza, P.; Hunkeler, M.; Kapsitidou, D.; Donckele, E. J.; Annunziato, S.; Wiedmer, L.; Jones, K. F. M.; DeMarco, B.; Quan, C.; et al. A Degron-Mimicking Molecular Glue Drives CRBN Homo-Dimerization and Degradation. *Nat. Commun.* **2025**, *16* (1), 10157. https://doi.org/10.1038/s41467-025-65094-3.

[S17] Annunziato, S.; Quan, C.; Donckele, E. J.; Lamberto, I.; Bunker, R. D.; Zlotosch, M.; Schwander, L.; Murthy, A.; Wiedmer, L.; Staehly, C.; et al. Cereblon Induces G3BP2 Neosubstrate Degradation Using Molecular Surface Mimicry. *Nat. Struct. Mol. Biol.* **2026**, *33* (3), 479–487. https://doi.org/10.1038/s41594-025-01738-8.

[S18] Kroupova, A.; Spiteri, V. A.; Rutter, Z. J.; Furihata, H.; Darren, D.; Ramachandran, S.; Chakraborti, S.; Haubrich, K.; Pethe, J.; Gonzales, D.; et al. Design of a Cereblon Construct for Crystallographic and

Biophysical Studies of Protein Degraders. *Nat. Commun.* **2024**, *15* (1), 8885. https://doi.org/10.1038/s41467-024-52871-9.

[S19] Sievers, Q. L.; Petzold, G.; Bunker, R. D.; Renneville, A.; Słabicki, M.; Liddicoat, B. J.; Abdulrahman, W.; Mikkelsen, T.; Ebert, B. L.; Thomä, N. H. Defining the Human C2H2 Zinc Finger Degrome Targeted by Thalidomide Analogs through CRBN. *Science* **2018**, *362* (6414), eaat0572. https://doi.org/10.1126/science.aat0572.

[S20] Matyskiela, M. E.; Clayton, T.; Zheng, X.; Mayne, C.; Tran, E.; Carpenter, A.; Pagarigan, B.; McDonald, J.; Rolfe, M.; Hamann, L. G.; et al. Crystal Structure of the SALL4–Pomalidomide–Cereblon–DDB1 Complex. *Nat. Struct. Mol. Biol.* **2020**, *27* (4), 319–322. https://doi.org/10.1038/s41594-020-0405-9.

[S21] Lu, X.; Wang, X.; Yang, Z.; Wang, X.; Wang, L.; Xu, C.; Lo, I.-C.; Geng, C.; Wang, L.; Pu, Y.; et al. Molecular Glue Degraders of HuR Suppress BRAF-Mutant Colorectal Cancer. *Nature* **2026**, *655* (8123), 780–789. https://doi.org/10.1038/s41586-026-10613-5.

[S22] Pei, Y.; Lin, W.; Li, X.; Meng, Y.; Yin, Y.; Pan, B.; Zhou, L.; Cao, L.; Cang, Y.; Jiang, Y.; et al. Selective CDK2 Degradation via Noncanonical Recruitment. *J. Med. Chem.* **2026**, *69* (13), 15996–16024. https://doi.org/10.1021/acs.jmedchem.6c01264.

[S23] Ojeda, S.; Wang, M.; Baek, K.; Bourgeois, W.; Sommerschield, A.; Yue, H.; Metivier, R. J.; Karagiannis, P.; Levitz, T. S.; Xiong, Y.; et al. Degron-Independent Recruitment of KAT2A Expands the Target Space of CRBN Molecular Glues. *Science* **2026**, *393* (6807), 188–194. https://doi.org/10.1126/science.aef5391.

[S24] Ting, P. Y.; Borikar, S.; Kerrigan, J. R.; Thomsen, N. M.; Aghania, E.; Hinman, A. E.; Reyes, A.; Pizzato, N.; Fodor, B. D.; Wu, F.; et al. A Molecular Glue Degrader of the WIZ Transcription Factor for Fetal Hemoglobin Induction. *Science* **2024**, *385* (6704), 91–99. https://doi.org/10.1126/science.adk6129.

[S25] Nishida, Y.; Impedovo, V.; Ayoub, E.; Baran, N.; Scruggs, D. A.; Mizuno, H.; Khazaei, S.; Ostermann, L. B.; Kamachi, K.; Zhang, L.; et al. A Dual MYC and GSPT1 Protein Degrader for MYC-Driven Hematologic Malignancies. *Blood* **2026**, *148* (18), 2278–2293. https://doi.org/10.1182/blood.2025030170.

[S26] Nicholson, H. E.; Whittington, D. A.; Bruzzese, F. J.; Lazarides, K.; Martires, L. C. M.; Tonini, M. R.; Jenkins, H. N.; Zhang, M.; Shahagadkar, P.; Pratt, C. B.; et al. TNG961 Is a Selective Oral HBS1L Molecular Glue Degrader for the Treatment of FOCAD-Deleted Cancers. *Cancer Discovery* **2026**, *16* (9), 1884–1902. https://doi.org/10.1158/2159-8290.CD-26-0040.

[S27] Conery, A. R.; La, D. S.; Alekseyenko, A. A.; Marcoux, D.; Bart, A. G.; Harlow, M. L.; Arsenault, P. R.; Cantone, N. R.; Casaubon, R. L.; Constan, A.; et al. TRI-611, a Selective, Brain-Penetrant Molecular

Glue Degrader of ALK. *Nature* **2026**, *658* (8134), 241–249. https://doi.org/10.1038/s41586-026-10998-3.

[S28] Kerrigan, J. R.; Thomsen, N. M.; Cernijenko, A.; Kochanek, S. E.; Dewhurst, J.; O’Brien, G.; Ware, N. F.; Sanchez, C. C.; Manning, J. R.; Ma, X.; et al. Discovery and Optimization of First-in-Class Molecular Glue Degraders of the WIZ Transcription Factor for Fetal Hemoglobin Induction to Treat Sickle Cell Disease. *J. Med. Chem.* **2024**, *67* (22), 20682–20694. https://doi.org/10.1021/acs.jmedchem.4c02251.

[S29] Kim, S.; Chen, J.; Cheng, T.; Gindulyte, A.; He, J.; He, S.; Li, Q.; Shoemaker, B. A.; Thiessen, P. A.; Yu, B.; et al. PubChem 2025 Update. *Nucleic Acids Res.* **2025**, *53* (D1), D1516–D1525. https://doi.org/10.1093/nar/gkae1059.

[S30] Landrum, G. *RDKit: Open-Source Cheminformatics Software*, version 2026.03.1; https://www.rdkit.org.

[S31] Wang, S.; Witek, J.; Landrum, G. A.; Riniker, S. Improving Conformer Generation for Small Rings and Macrocycles Based on Distance Geometry and Experimental Torsional-Angle Preferences. *J. Chem. Inf. Model.* **2020**, *60* (4), 2044–2058. https://doi.org/10.1021/acs.jcim.0c00025.

[S32] Halgren, T. A. Merck Molecular Force Field. I. Basis, Form, Scope, Parameterization, and Performance of MMFF94. *J. Comput. Chem.* **1996**, *17* (5–6), 490–519. https://doi.org/10.1002/(SICI)1096-987X(199604)17:5/6<490::AID-JCC1>3.0.CO;2-P.

[S33] Bondi, A. van der Waals Volumes and Radii. *J. Phys. Chem.* **1964**, *68* (3), 441–451. https://doi.org/10.1021/j100785a001.
